# Contrasting drought responses of rhizospheric and endophytic bacterial communities reveal distinct ecological assembly patterns in date palm

**DOI:** 10.64898/2026.12.13.773762

**Authors:** Mahmoud W. Yaish, Aala M. Aljabri, Aslia Asif

## Abstract

Drought can restructure plant-associated microbiomes, but its effects on bacterial community organization across soil and internal root habitats remain poorly understood in date palm (*Phoenix dactylifera* L.). Root-associated soil (SA) and root endophytic (RA) bacterial communities were examined under control and drought conditions using 16S rRNA gene amplicon sequencing, phylogenetic analyses, and ecological null models. Although alpha diversity did not differ significantly between treatments, drought-associated changes in community composition differed between compartments. In SA, significant changes in bacterial composition and amplicon sequence variants (ASV) membership were detected, accompanied by increased community heterogeneity. However, in RA, significant changes were detected in ASV membership but not in abundance-weighted community composition. Differential-abundance analysis identified 34 FDR-significant taxonomic associations in SA, of which only *Thermodesulfobacteriota* and *Desulfuromonadia* passed sensitivity analysis, and the low-abundance ASVs contributed substantially to SA community differentiation. Drought significantly weakened phylogenetic clustering in SA, although all pairwise comparisons remained consistent with homogeneous selection. In contrast, RA communities exhibited more heterogeneous inferred assembly processes. Taxonomy-based functional prediction identified nine significantly altered categories in SA, including increased representation of sulfur-associated functions and chemoheterotrophy and reduced representation of organic-polymer degradation functions; however, no significant changes in predicted functional composition were detected in RA. These findings reveal distinct drought-associated patterns of bacterial community restructuring and ecological assembly across the date palm soil-root interface, despite the absence of significant changes in alpha diversity. These insights may guide future screening of drought-associated bacteria as potential biofertilizer candidates for sustainable date palm cultivation under water-limited conditions.

## Introduction

Drought is a major environmental constraint affecting plant growth, productivity, and soil microbial communities (1, 2). The increasing frequency and intensity of drought events under climate change alter plant-soil interactions, particularly in arid and semi-arid regions, including the Middle East (3). Plants adapted to these environments possess morphological, physiological, and biochemical alterations that enhance water acquisition, reduce water loss, and protect cellular structures against dehydration (4).

The date palm is a major perennial crop in arid agroecosystems, well adapted to drought, high temperatures, and salinity, traits that make it a relevant agricultural system for investigating plant-microbiome interactions under prolonged drought stress (5–7). In Oman, date palm accounts for approximately 80% of fruit crop production and 50% of the total agricultural area (8).

Beyond their inherent stress-tolerance mechanisms, plants may benefit from root-associated and endophytic bacteria that enhance tolerance to abiotic stress (9). Previous studies have shown that date palm-associated bacteria can enhance plant growth and stress tolerance under drought and saline conditions (10–13). These beneficial bacteria are often categorized as plant growth-promoting bacteria (PGPB), which can support plant growth through several direct and indirect mechanisms (14) such as extracellular polymeric substance production and biofilm formation, osmoprotectant accumulation, modulation of plant antioxidant defenses, regulation of phytohormone signaling, and production of metabolites involved in stress responses (15, 16). Thus, understanding the diversity and ecological organization of root-associated bacterial communities may provide a foundation for developing microbiome-based strategies to support plant cultivation under water-limited conditions (17).

Previous studies have investigated date palm root-associated bacterial communities, with considerable emphasis on their responses to salinity (13, 18). These studies have shown that soil salinity and saline irrigation can alter bacterial community composition in the rhizosphere and internal root tissues (10, 13, 14, 19). Under drought and heat conditions, distinct bacterial assemblages have also been reported across heterogeneous oasis soils, highlighting the influence of local environmental conditions on microbial community composition (20).

Compartment-specific community assembly has been reported in salt-tolerant date palm cultivars (21). However, the compartment-specific effects of drought on core microbiome persistence, phylogenetic structure, ecological assembly processes, and predicted functional potential remain insufficiently investigated in date palm rhizosphere and endosphere. Therefore, a comprehensive assessment of these bacterial communities is needed to better understand their compartment-specific responses to drought in date palm.

We hypothesized that drought alters bacterial community composition, phylogenetic structure, ecological assembly processes, and predicted functional potential in a compartment-dependent manner, with distinct responses in root-associated soil (SA) and root endophytes (RA) bacterial communities. To test this hypothesis, we aimed to (I) assess drought-associated changes in bacterial diversity, community heterogeneity, and taxonomic composition across compartments; (II) examine core microbiome persistence and shared and compartment-specific ASVs; (III) evaluate phylogenetic structure and the relative contributions of deterministic and stochastic processes to community assembly; (IV) identify drought-associated taxa and changes in predicted functional potential; and (V) assess bacterial community differentiation across the soil-root interface.

This study provides insights into how drought shapes bacterial community diversity, composition, and ecological assembly across the soil and root endophytic compartments of date palm.

## Materials and methods

### 2.1 Plant growth conditions and experimental design

Soil was collected from the upper 20 cm of the rhizosphere of several date palm trees at a farm in Al-Rustaq, Oman (23.3908° N, 57.4244° E), and subsequently used as the growth substrate for date palm seedlings under experimental conditions. Soil physicochemical properties were analyzed in triplicate using pooled rhizosphere soil samples collected from plants subjected to well-watered control and drought-stress conditions. Analyses were conducted at the Soil and Water Research Laboratory, Sultan Qaboos University, Oman, using standard analytical procedures.

Soil samples were air-dried, homogenized, and sieved before analysis. Soil pH was measured in a soil-water suspension using a calibrated pH meter (Jenway Model 3510, Jenway Ltd., United Kingdom), while electrical conductivity (EC) was measured using a conductivity meter (Mettler Toledo SevenEasy, Switzerland) and expressed in mS/cm. Soil organic matter content was determined using the loss-on-ignition (LOI) method. Briefly, 5 g of air-dried soil was oven-dried at 105 °C for 24 h in pre-weighed crucibles, followed by ignition at 450 °C for 3 h in a muffle furnace (Nabertherm LE 24/11/R7, Germany). Soil texture was determined using the hydrometer method (ALLA France normalized hydrometer, France) to quantify sand, silt, and clay fractions and classify soil texture. Sodium (Na), potassium (K), calcium (Ca), and magnesium (Mg) concentrations were measured using inductively coupled plasma optical emission spectrometry (ICP-OES; Thermo Scientific iCAP PRO, Thermo Fisher Scientific, USA). Volumetric water content (VWC), temperature, and bulk electrical conductivity were monitored before and at the end of the experimental period using a 5TE soil moisture sensor (Decagon Devices, USA). All measurements were performed in triplicate to assess analytical reproducibility.

Seeds of the Omani date palm cultivar “Naghal” were washed under running tap water to remove residual fruit tissues and sugars, soaked overnight, and surface-sterilized using 75% (v/v) ethanol for 10 min followed by 0.5% sodium hypochlorite for 10 min. Subsequently, the seeds were rinsed with sterile distilled water containing 1% (v/v) Tween-20, followed by several rinses with sterile distilled water. The seeds were germinated in moist, sterile perlite at 37°C for 10 days. Following germination, five germinated seeds were transplanted into each 3-L pot containing the collected soil. All experimental pots were initially irrigated regularly with 100 mL of sterile distilled water every 2-3 days for six weeks. Subsequently, the pots were divided into two treatment groups: a well-watered control group, which continued to receive regular irrigation, and a drought-stress group, for which irrigation was withheld for an additional six weeks to impose drought stress. Plants were maintained at 28°C under a 16-h light/8-h dark cycle. Visible symptoms of water stress were observed in drought-treated plants at the end of the treatment period.

At the end of the experimental period, root-associated soil and root tissues were collected to characterize the SA and RA bacterial communities, respectively.

Root systems were excavated and gently shaken to remove loosely adhering soil. The remaining tightly attached soil was collected using a sterile brush. For endophytic community analysis, roots collected from both treatments were thoroughly washed with tap water and surface-sterilized following previously established protocols (22, 23).

The experimental design included two microbial compartments, SA and RA, under control and drought treatments. Five biological replicates were collected for each compartment and treatment, yielding 20 samples across four groups: SA control (SAC), SA drought (SAD), RA control (RAC), and RA drought (RAD). Each pot contained five date palm plants and served as an independent biological experimental unit. SA and RA samples from four plants per pot were pooled separately to obtain one biological sample per compartment per pot. Following DNA quality assessment, five biological replicates per treatment and microbial compartment were retained for sequencing and downstream analyses. Although SA and RA samples originated from the same pots, some root DNA samples failed quality control, preventing complete pairing in the final analyses. Consequently, SA and RA were analyzed as unpaired groups.

### 2.2 DNA extraction and 16S rRNA gene sequencing

Total DNA was extracted from the SA samples using the DNeasy PowerLyzer PowerSoil Kit (QIAGEN, Germany) and from surface-sterilized root tissues (RA samples) using the DNeasy Plant Mini Kit (QIAGEN, Germany), following the manufacturers’ instructions. DNA concentration and purity were assessed with a NanoDrop 2000 spectrophotometer (Thermo Scientific, USA), and DNA integrity was evaluated by electrophoresis on 1% agarose gels prepared in Tris-acetate-EDTA (TAE) buffer. The V3-V4 region of the prokaryotic 16S rRNA gene was amplified with primers Bakt_341F (5′-CCTACGGGNGGCWGCAG-3′) and 805R (5′-GACTACHVGGGTATCTAATCC-3′) (24). Amplicon library preparation and sequencing were performed by Macrogen (South Korea), as a service provider. The targeted region was approximately 460 bp, and the libraries were sequenced on an Illumina MiSeq platform (Illumina Inc., San Diego, CA, USA).

### 2.3 Read preprocessing, ASV inference, and taxonomic classification

Primer sequences were removed using Cutadapt version 5.2 (25) before quality filtering. Low-quality reads were then removed, followed by error-rate estimation and inference of the ASVs to resolve variants while accounting for sequencing errors. Paired-end reads were merged to reconstruct the targeted 16S rRNA gene region, and chimeric sequences were removed to reduce PCR-derived artifacts. These steps were performed with DADA2 version 1.40.0 (26) in R version 4.6.1 (27). ASVs were taxonomically classified with DADA2 and the SILVA reference database (release 138.2, 11 July 2024), using a minimum bootstrap confidence of 50 and enabling reverse-complement checking to accommodate differences in sequence orientation (28). Chloroplast- and mitochondrion-assigned ASVs were excluded before downstream analyses to remove organelle-derived sequences. Archaeal ASVs were retained in the processed datasets but represented only 0.081% and 0.007% of microbial sequencing reads in SA and RA samples, respectively.

### 2.4 Multiple-sequence alignment and phylogenetic reconstruction

Phylogenetic relationships among representative bacterial ASVs from SA and RA communities were reconstructed using a multiple-sequence alignment with DECIPHER version 3.8.1 (29) and maximum-likelihood phylogenetic inference with phangorn version 2.12.1 (30). Identical ASV sequences shared across compartments were included only once. A neighbor-joining tree was used as the starting point for maximum-likelihood optimization, and the best-fitting nucleotide substitution model was selected using the Bayesian information criterion (BIC) (31). Branch support was evaluated using 1,000 bootstrap replicates, and the resulting tree was midpoint-rooted and annotated with taxonomic, compartment, and treatment information.

Phylogenetic analyses were performed using compartment-specific reference trees and the corresponding ASV datasets retained for each analysis. For SA, the validated reference phylogeny contained 10,255 ASVs (Table S2), of which 10,202 were retained for Faith’s phylogenetic diversity (PD) calculations (32) following rarefaction to 60,000 reads per sample. The 53 ASVs not retained had low original abundances (1-5 reads per ASV, totaling 111 reads). For RA, the reference phylogeny contained 605 ASVs (Table S3), whereas the weighted UniFrac analysis used a phylogenetic tree containing 431 ASVs, corresponding to the dataset rarefied to 450 reads per sample. The phylogenetic trees used for SA Faith’s PD and RA weighted UniFrac calculations were matched to their respective ASV datasets.

### 2.5 Alpha and beta diversity analyses

Sequencing depth and sampling completeness were assessed using sample-level read counts and rarefaction curves. Differences in microbial read counts and observed ASV richness between control and drought treatments were evaluated separately within each compartment using two-sided Welch’s t-tests. Alpha diversity was assessed for SA and RA communities using five metrics: observed ASV richness, Shannon diversity (33), Gini-Simpson diversity (34), Pielou’s evenness (35), and Faith’s phylogenetic diversity (PD) (32). Faith’s PD was calculated as the total branch length connecting the ASVs detected within each sample. To standardize sequencing effort, ASV abundance tables were rarefied to 60,000 reads per sample for SA and 450 microbial reads per sample for RA, retaining five biological replicates per treatment in each compartment. Treatment-associated differences in alpha diversity were evaluated separately within each compartment using two-sided exact treatment-label permutation tests. The resulting P-values were adjusted separately within each compartment across the five alpha-diversity metrics using the Benjamini-Hochberg false discovery rate (FDR) procedure (36), with statistical significance defined as q < 0.05. Faith’s PD was calculated using compartment-specific rooted phylogenetic trees, and absolute PD values were not compared between compartments because of differences in sequencing depth, rarefaction thresholds, and phylogenetic reference trees.

Beta diversity was assessed using Bray-Curtis dissimilarity calculated from nonrarefied ASV relative abundances with the vegan R package (version 2.7-6) (37, 38), Jaccard dissimilarity was used to assess differences in ASV presence-absence in both SA and RA communities, independently of relative abundance (39), and weighted UniFrac was used, incorporating phylogenetic relationships and relative abundances (40–42). Weighted UniFrac analyses used rooted phylogenetic trees containing 10,255 ASVs for SA and 431 ASVs for RA. While nonrarefied ASV abundances were retained for Bray-Curtis analysis in both compartments and for weighted UniFrac analysis in SA, the RA data were rarefied to 450 reads per sample for weighted UniFrac analysis to standardize sequencing depth because of their substantially lower read counts.

Principal coordinates analysis (PCoA) was used to visualize patterns of microbial community dissimilarity between control and drought treatments within each compartment.

Treatment-associated differences in community composition were initially assessed separately within SA and RA using permutational multivariate analysis of variance (PERMANOVA) with exact treatment-label permutations (43). The combined analysis evaluated compartment and treatment effects with an additive PERMANOVA model and their interaction with a factorial model, using 9,999 permutations restricted within compartments for both models. Because complete pot-level pairing between SA and RA samples was unavailable, the combined analysis treated samples as unpaired observations.

Multivariate dispersion was evaluated using PERMDISP (44) to assess whether the dispersion of samples around their group centroids differed between treatments or among compartment-treatment groups.

Pairwise Bray-Curtis dissimilarities were used to assess within- and between-treatment community variation. Excess between-treatment dissimilarity was calculated as the difference between mean between-treatment and within-treatment dissimilarities. Significance was evaluated using exact treatment-label permutation tests with Benjamini-Hochberg FDR correction across four comparisons.

### 2.6 Taxonomic composition and differential abundance

Taxonomic composition was examined from phylum to genus using sample-level relative abundances derived from nonrarefied, quality-filtered microbial ASV count matrices. For the broader genus-level comparison, genera with a mean relative abundance ≥0.5% in at least one compartment were included. Taxonomic composition plots and heatmaps were generated in R using the original relative abundances, without renormalizing the selected taxa or applying row-wise Z-score standardization. For genus-level comparisons, the ten most abundant classified genera were selected separately from root-associated soil and root endophytic communities, giving a total of 20 genera. Their mean relative abundances under control and drought conditions were displayed in a chord diagram using the circlize R package. Abundances were calculated relative to the genus-classified fraction, without renormalizing the selected genera. At the class level, taxa with a mean relative abundance ≥1% in either compartment were included in a heatmap generated using the ComplexHeatmap R package (45). The heatmap showed the relative abundances of these classes across individual biological replicates, expressed as percentages of total cleaned, nonrarefied microbial reads, without renormalization or row-wise standardization.

Differential abundance was assessed using Analysis of Compositions of Microbiomes with Bias Correction 2 (ANCOM-BC2), implemented in the ANCOMBC R package (version 2.14.0), to identify taxa with drought-associated abundance differences while accounting for sampling-fraction bias (46, 47). Analyses were performed separately for SA and RA communities from phylum to ASV, with treatment as the explanatory variable and structural-zero detection enabled. A combined model incorporating compartment, treatment, and their interaction assessed compartment-specific drought responses. For this analysis, taxa were required to occur in at least three samples from each compartment, and structural-zero detection was disabled. P-values were adjusted separately at each taxonomic rank using the FDR procedure, with significance defined as q < 0.05 (36). Pseudocount sensitivity analyses were conducted to assess the robustness of the identified taxonomic associations (46).

### 2.7 Core microbiome and cross-compartment ASV sharing

Core microbiome analysis was conducted to identify bacterial ASVs consistently detected in SA and RA communities across control and drought treatments. Persistent-core ASVs were defined as those present in at least 80% of samples within each compartment (≥8 of 10 samples), whereas treatment-specific core ASVs were identified using the same prevalence threshold (≥4 of 5 biological replicates per treatment). ASVs were classified as shared by both treatment-specific cores, exclusive to the control core, exclusive to the drought core, or non-core. The total number of distinct treatment-specific core ASVs was calculated as the union of the two core sets, and the proportion shared was determined as the number of ASVs in their intersection divided by the number in their union. Prevalence-based analyses were also conducted at the genus level to characterize consistently detected and non-core genera. The contribution of each core category to microbial abundance was calculated as the percentage of total sequencing reads assigned to its constituent ASVs.

Cross-compartment ASV sharing was assessed by exact nucleotide-sequence matching across the V3-V4 region using R. Identical ASVs detected in both compartments were classified as shared, and their prevalence and relative abundance were quantified. Sharing was evaluated between persistent cores and separately within control and drought treatments. For each treatment, the proportion of shared endophytic ASVs was calculated relative to the total number of distinct endophytic ASVs detected across its five replicates. Sample-level sharing was expressed as the percentage of ASVs in each RA sample that were also present in the pooled SA ASV set from the corresponding treatment. ASVs detected in SAC but not RAC, and detected in both SAD and RAD, were further examined for their prevalence and relative abundance in RA samples and their taxonomic assignments. Exploratory differences in detection frequency were assessed using Fisher’s exact test (48).

### 2.8 Phylogenetic community structure and drought responses

Phylogenetic community structure was evaluated using abundance-weighted standardized effect sizes of mean pairwise phylogenetic distance (SES.MPD) and mean nearest-taxon distance (SES.MNTD), calculated with the picante R package, version 1.8.4 (49). Observed phylogenetic distances were standardized against null distributions generated by 199 taxon-label randomizations for SA and 999 for RA. Negative SES values indicated phylogenetic clustering, whereas positive values indicated phylogenetic overdispersion relative to null expectations. Drought-associated changes were assessed separately within each compartment by comparing mean SES values between control and drought treatments. Compartment-specific differences in drought responses were evaluated using an interaction contrast defined as (SA drought − SA control) − (RA drought − RA control). Statistical significance was evaluated using exact two-sided permutation tests, with treatment labels permuted within compartments. P-values for SES.MPD and SES.MNTD were adjusted using the FDR procedure (36).

### 2.9 Phylogenetic turnover and ecological community assembly

Phylogenetic turnover and ecological community assembly were assessed using the beta nearest-taxon index (βNTI), derived from the beta mean nearest-taxon distance (βMNTD) (50). Abundance-weighted βMNTD was calculated for SA, whereas unweighted βMNTD was used for RA because of its lower ASV richness, uneven abundance distributions, and sequencing depth. Observed βMNTD values were standardized against null distributions generated from 999 phylogenetic tip-label randomizations (50). βNTI was calculated as (observed βMNTD − mean null βMNTD)/SD of null βMNTD.

For SA, βNTI was calculated using an optimized R implementation of abundance-weighted βMNTD and phylogenetic null-model randomization, employing taxon-label index permutations and parallel computation with eight workers. The optimized calculations were independently validated against reference implementations, including verification of phylogenetic distance calculations and null-model procedures using the picante R package (version 1.8.4) (49). Pairwise comparisons with βNTI < −2 were classified as consistent with homogeneous selection, whereas βNTI > +2 indicated patterns consistent with variable selection. Comparisons with |βNTI| ≤ 2 were further classified using the abundance-based Raup-Crick metric derived from Bray-Curtis dissimilarity (RCBray), calculated with 999 null-model randomizations (50, 51). RCBray values > +0.95 were interpreted as evidence consistent with dispersal limitation, values < −0.95 were interpreted as consistent with homogenizing dispersal, and intermediate values were classified as undominated, indicating that no single assembly process predominated under the applied framework. RCBray classification was performed for RA pairwise comparisons using |βNTI| ≤ 2. Treatment-associated phylogenetic turnover was quantified separately within each compartment as the difference between the mean between-treatment βNTI (control-drought) and the average of the two within-treatment means (control-control and drought-drought). Statistical significance was evaluated using exact sample-level treatment-label permutation tests, with labels permuted at the sample level to preserve the dependence structure among pairwise comparisons. Because abundance-weighted βMNTD was used for SA and unweighted βMNTD for RA, direct numerical comparisons of βNTI between compartments were avoided. Instead, compartment-specific patterns and the relative contributions of the five inferred ecological assembly processes were compared descriptively.

### 2.10 Functional prediction and statistical analysis using FAPROTAX

Potential bacterial ecological functions were predicted from taxonomic assignments using Functional Annotation of Prokaryotic Taxa (FAPROTAX) version 1.2.12 (52). Functional assignments were summarized separately for SA and RA under control and drought conditions. Annotation coverage was calculated as both the proportion of ASVs assigned to at least one functional category and the abundance-weighted proportion of reads associated with functionally annotated ASVs. Overlapping assignments were retained because individual taxa may be associated with multiple ecological functions. For each predicted functional category, drought-associated changes were calculated as the difference in mean relative abundance between drought and control samples within each compartment. Statistical significance was assessed separately within each compartment using two-sided exact permutation tests. P-values were adjusted across functional categories within each compartment using the FDR procedure, with significance defined as q < 0.05 (36). Overall functional community composition was evaluated using Bray-Curtis dissimilarity and PCoA, and treatment-associated differences and multivariate dispersion were assessed using PERMANOVA and PERMDISP, respectively, in the vegan R package, version 2.7-6 (38, 43, 44); and the taxonomic contributions to FDR-supported functions were examined descriptively.

## Results

### 3.1. Soil physicochemical characteristics

At the start of the experiment, soil VWC did not differ significantly between control and drought treatments (P > 0.05). However, by the end of the experiment, VWC was significantly lower under drought (0.017 ± 0.012 m³/m³) than under control conditions (0.201 ± 0.043 m³/m³; P < 0.001). The drought treatment significantly altered several physicochemical properties of SA (Table 1). Soil pH decreased from 7.47 ± 0.06 under control conditions to 7.27 ± 0.06 under drought (q = 0.027), whereas the concentrations of Na, K, Ca, and Mg increased significantly. Specifically, Na increased from 289.13 ± 3.76 to 403.9 ± 6.60 ppm, K from 127.57 ± 2.11 to 219.40 ± 4.20 ppm, Ca from 326.27 ± 3.90 to 417.80 ± 7.80 ppm, and Mg from 201.77 ± 3.25 to 291.17 ± 4.65 ppm (q ≤ 0.001 for all four elements). In contrast, soil electrical conductivity (EC) decreased slightly from 9.52 ± 0.04 to 9.43 ± 0.03 mS/cm, but this difference was not significant after FDR correction (q = 0.059). Similarly, organic matter content did not differ significantly between treatments (q > 0.05). Soil texture analysis indicated that both control and drought treatments were dominated by sand (80.40% and 81.03%, respectively), followed by silt (19.57% and 18.93%, respectively), with negligible clay content (<0.1%). Neither sand nor silt content differed significantly between treatments (q = 0.378 for both).

**Table 1.**
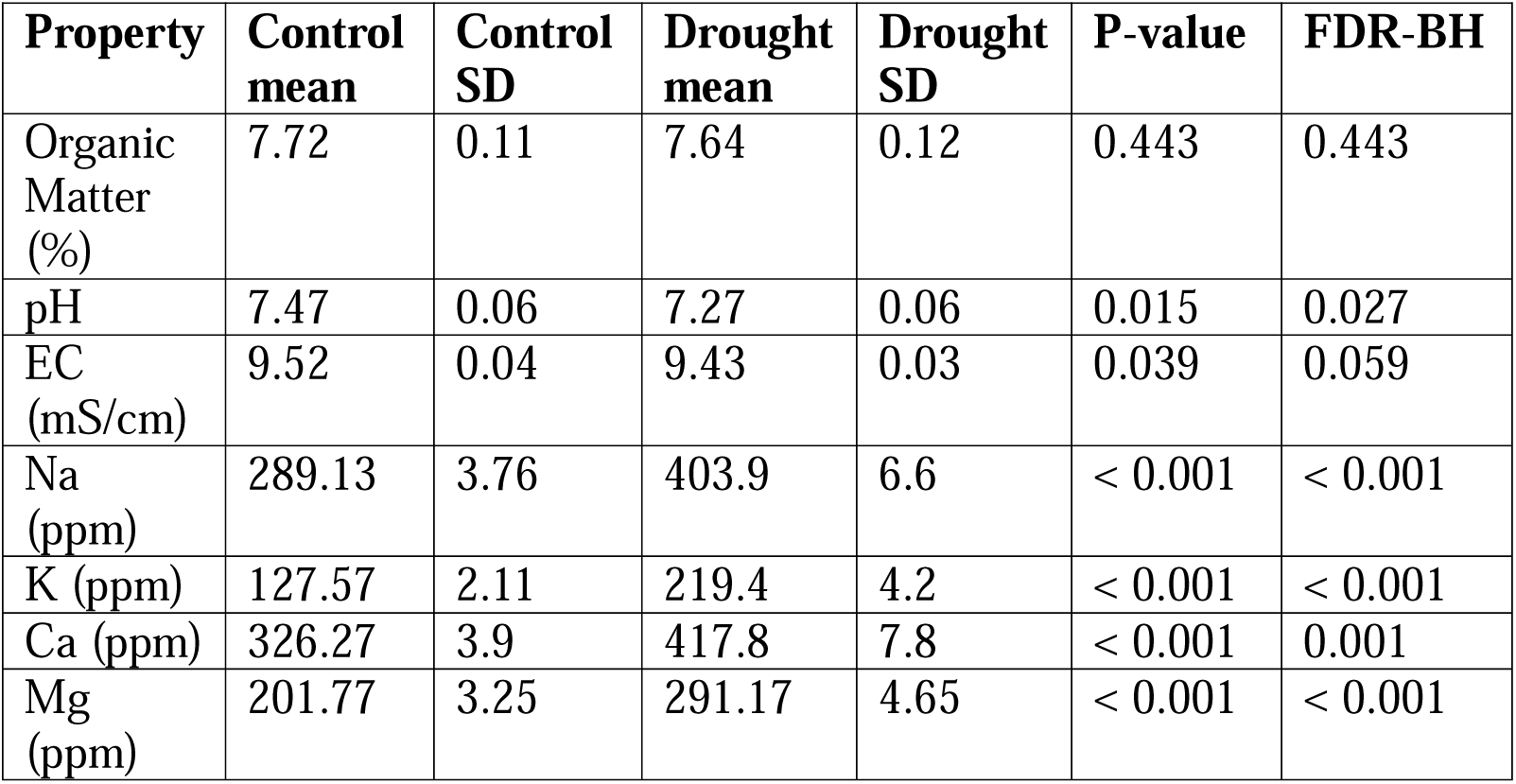
Physicochemical properties of date palm root-associated soil samples under control and drought conditions (mean ± SD, n = 3). P-values were calculated using Welch’s *t*-test and adjusted using the Benjamini-Hochberg FDR procedure.

### 3.2 Sequencing quality, microbial read recovery, and ASV richness

Sequencing generated 864,833 and 856,039 raw read pairs from SA samples under control and drought conditions, respectively, whereas 760,394 and 719,571 read pairs were generated from RA samples under the corresponding treatments (Table S1). After primer removal, quality filtering, paired-end merging, chimera removal, and exclusion of chloroplast- and mitochondrion-assigned sequences, 387,680 and 371,674 microbial reads were retained from control and drought SA samples, respectively, whereas 11,787 and 18,175 microbial reads were recovered from the corresponding RA samples. Mean observed ASV richness per sample was 3,207 ± 213 under control conditions and 3,086 ± 325 under drought in SA communities, compared with 114 ± 39 and 89 ± 44 in RA communities, respectively. Neither final microbial read counts nor observed ASV richness differed significantly between control and drought treatments within either compartment (Welch’s two-sample t-test, P > 0.05).

Sequencing quality assessment of trimmed reads indicated consistently high base-call quality across all libraries. In SA samples, Q20 values ranged from 99.00% to 99.25% under control conditions and from 98.95% to 99.20% under drought, whereas Q30 values ranged from 96.51% to 97.26% and from 96.44% to 97.10%, respectively. Similarly, RA libraries exhibited Q20 values of 98.91-99.13% under control conditions and 98.81-99.09% under drought, with corresponding Q30 values of 96.34-96.92% and 96.00-96.78%, respectively. Overall, Q20 and Q30 values remained consistently high across both compartments and treatments, although microbial read recovery was substantially lower in RA than in SA samples.

### 3.3 Alpha diversity of SA and RA under drought

Rarefaction analysis revealed substantial differences in sequencing depth and diversity recovery between SA and RA bacterial communities (Figure S1). With increasing sequencing depth, rarefaction curves for SA samples showed progressively smaller increases in observed ASV richness, Shannon diversity, Gini-Simpson diversity, and Faith’s phylogenetic diversity (Figure S1A, C, E, G), suggesting that the sequencing depth captured much of the detectable bacterial diversity. In contrast, rarefaction curves for RA samples showed less pronounced saturation, particularly for observed ASV richness and Faith’s phylogenetic diversity, whereas Shannon and Gini-Simpson diversity tended to be more stable. The substantially lower sequencing depth in RA samples may have limited the detection of low-abundance taxa (Figure S1B, D, F, H).

To standardize sequencing effort, samples were rarefied to 60,000 reads for SA and 450 microbial reads for RA, retaining five biological replicates per treatment in each compartment.

At these standardized sequencing depths, none of the five alpha-diversity metrics differed significantly between control and drought treatments after multiple-comparison correction (Figure 1A-J). In SA communities, observed ASV richness (q = 0.675), Shannon diversity (q = 0.516), Gini-Simpson diversity (q = 0.159), Pielou’s evenness (q = 0.516), and Faith’s phylogenetic diversity (q = 0.849) showed no significant treatment-associated differences (Figure 1A-E). Although Gini-Simpson diversity exhibited a nominal treatment-associated difference (P = 0.032), it did not remain significant after Benjamini-Hochberg FDR correction (q = 0.159). Similarly, RA communities showed no significant differences in observed ASV richness (q = 0.754), Shannon diversity (q = 0.881), Gini-Simpson diversity (q = 0.881), Pielou’s evenness (q = 0.881), or Faith’s phylogenetic diversity (q = 0.754; Figure 1F-J).

**Figure 1.**
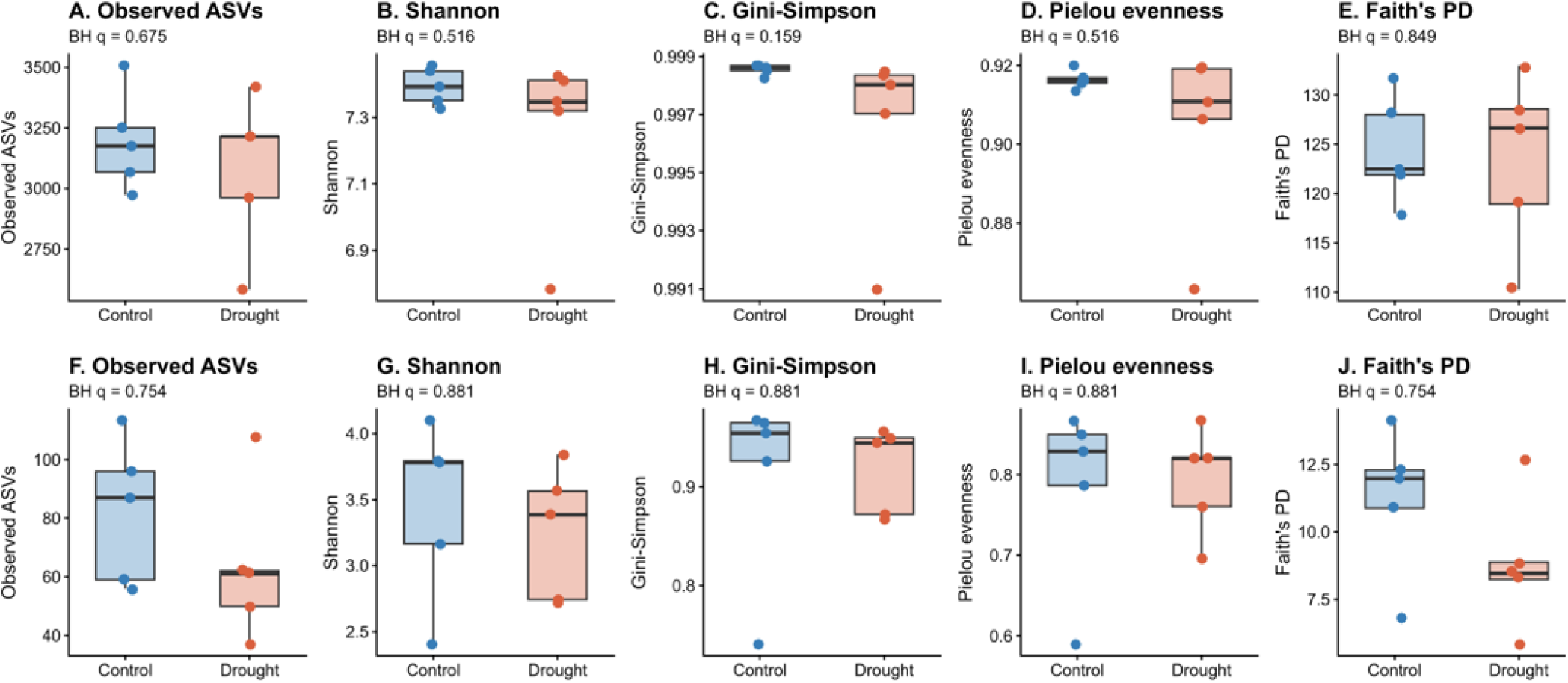
Alpha diversity of date palm root-associated soil (SA) and root endophytic (RA) bacterial communities under control and drought conditions. Observed ASV richness, Shannon diversity, Gini-Simpson diversity, Pielou’s evenness, and Faith’s phylogenetic diversity (PD) are presented for SA (A-E) and RA (F-J). Individual points represent biological replicates, and boxplots indicate the median and interquartile range. Treatment-associated differences were assessed using exact two-sided permutation tests, with P-values adjusted across the five diversity metrics separately within each compartment using the FDR procedure. Adjusted P-values (q-values) are displayed in the corresponding panels.

Although no statistically significant differences were observed, some alpha-diversity metrics showed numerical declines under drought. In RA communities, mean observed ASV richness decreased from 82.2 under control conditions to 63.6 under drought, representing a 22.6% reduction. Faith’s phylogenetic diversity also declined from 11.21 to 8.83, corresponding to a 21.2% reduction. In contrast, Faith’s phylogenetic diversity in SA communities remained nearly unchanged between control (124.41) and drought (123.49). However, none of these numerical differences was statistically significant, and the relatively low sequencing depth in RA samples warrants caution when interpreting these patterns.

Effect-size analysis using Hedges’ g showed higher soil Na, K, Ca, and Mg and lower pH and electrical conductivity under drought, but no clear changes in alpha diversity in soil or endophyte communities.

### 3.4 Drought-associated changes in bacterial community composition and beta diversity

Bray-Curtis-based PCoA of SA bacterial communities showed that the first two principal coordinates explained 44.97% and 16.02% of the variation, respectively, accounting for 61% of the total (Figure 2A). PERMANOVA identified a significant association between drought treatment and bacterial community composition (R² = 0.3063, exact P = 0.0079, q = 0.0079). However, multivariate dispersion also differed significantly between treatments (PERMDISP, P = 0.0307), with mean distance to the treatment centroid increasing from 0.187 under control conditions to 0.265 under drought, representing a 41.7% increase.

**Figure 2.**
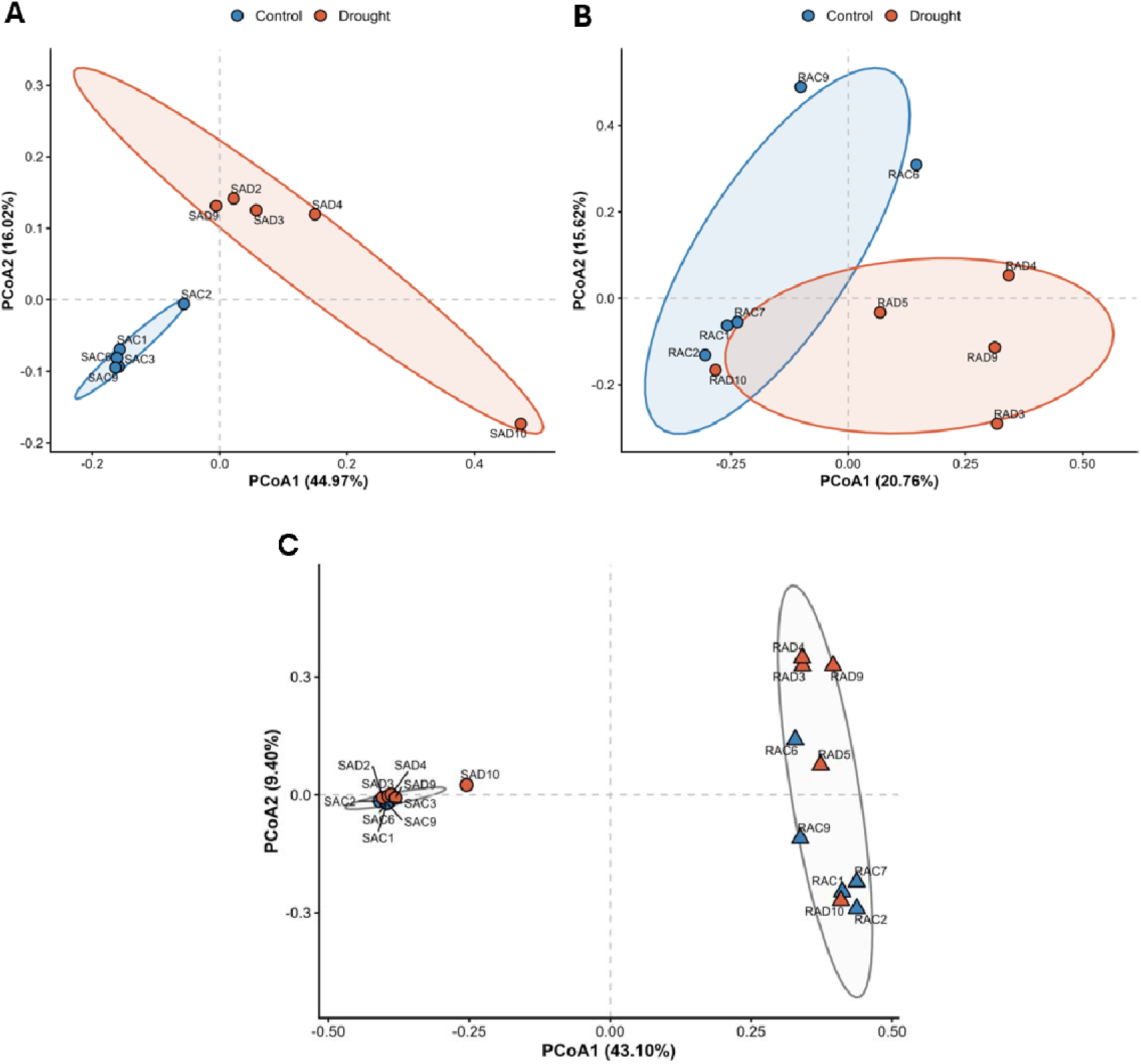
Drought-associated variation in root-associated bacterial community composition. PCoA based on Bray-Curtis dissimilarities calculated from nonrarefied ASV relative abundances for (A) root-associated soil (SA), (B) root endophytes (RA), and (C) both compartments combined. Experimental groups include SA control (SAC), SA drought (SAD), RA control (RAC), and RA drought (RAD), with five biological replicates per group. Sample labels identify individual biological replicates. Circles and triangles in (C) represent SA and RA samples, respectively.

Complementary beta-diversity analyses further characterized drought-associated differences in SA communities. Jaccard dissimilarity, reflecting differences in ASV presence and absence, revealed a significant treatment association (PERMANOVA R² = 0.1970, exact P = 0.0079, q = 0.0079), while multivariate dispersion did not differ significantly between treatments (PERMDISP, P = 0.0805). Weighted UniFrac also detected a significant treatment association (R² = 0.3307, exact P = 0.0079, q = 0.0079), although dispersion differed significantly between treatments (PERMDISP, P = 0.0386).

In RA communities, the first two principal coordinates of the Bray-Curtis PCoA explained 20.76% and 15.62% of the variation, respectively, accounting for 36.38% of the total (Figure 2B). Bray-Curtis PERMANOVA did not detect a statistically significant treatment association (R² = 0.1410, exact P = 0.0794, q = 0.1190), and multivariate dispersion did not differ significantly between treatments (PERMDISP, P = 0.7285). In contrast, Jaccard dissimilarity revealed a significant treatment association in ASV membership (R² = 0.1522, exact P = 0.0159, q = 0.0476), whereas multivariate dispersion remained nonsignificant (PERMDISP, P = 0.8147).

Weighted UniFrac did not detect a significant treatment association in RA communities (R² = 0.1429, exact P = 0.2540, q = 0.2540), and multivariate dispersion did not differ significantly between treatments (PERMDISP, P = 0.2984). Thus, among the three beta-diversity metrics examined, only the presence-absence-based Jaccard analysis identified a statistically significant drought-associated difference in RA bacterial community composition.

To evaluate compartment- and treatment-associated variation jointly, SA and RA ASV datasets were harmonized by exact nucleotide-sequence matching, and Bray-Curtis dissimilarities were calculated from within-sample relative abundances (Figure 2C). The combined PCoA revealed clear separation between compartments, with the first two principal coordinates explaining 43.10% and 9.40% of the variation, respectively. Consistent with this separation, compartment identity accounted for the largest proportion of community variation in the factorial PERMANOVA (R² = 0.4267, pseudo-F = 14.53). However, because permutations were restricted within compartments, the compartment effect was interpreted descriptively rather than as a formally tested difference between SA and RA communities. After accounting for compartment, drought treatment explained an additional 5.30% of community variation in the additive PERMANOVA model (R² = 0.0530, pseudo-F = 1.7326, restricted P = 0.0017). The compartment × treatment interaction was also significant in the factorial model (R² = 0.0506, pseudo-F = 1.7231, restricted P = 0.0045). Both analyses used 9,999 permutations restricted within compartments. However, multivariate dispersion differed significantly among the four compartment-treatment groups (PERMDISP, P = 0.0001), suggesting that differences in within-group heterogeneity may have contributed to the significant PERMANOVA results.

The compartment-associated separation was also reflected in the high mean between-compartment Bray-Curtis dissimilarity (0.987). Within SA, mean dissimilarity was 0.353 among samples receiving the same treatment and increased to 0.442 between control and drought samples. Corresponding values for RA were 0.811 and 0.844, respectively, showing substantially greater within-treatment compositional heterogeneity in RA than in SA communities. Nevertheless, between-compartment dissimilarity remained similarly high under control (0.985) and drought (0.986) conditions, with no statistically significant treatment-associated difference (exact permutation P = 0.668).

### 3.5 Taxonomic composition and drought-associated changes in the relative abundance of SA and RA communities

Taxonomic profiles at the phylum, class, order, family, and genus levels revealed distinct community compositions between SA and RA, where SA exhibited a greater proportion of low-abundance genera and a more distributed taxonomic composition than RA (Figure S2). Differences in taxonomic composition between control and drought samples were also clear in both compartments. Differential-abundance analysis using ANCOM-BC2 identified 34 significant bacterial taxa in SA after FDR correction (q < 0.05), comprising one phylum, one class, seven orders, 19 families, and six genera. Six genus-level taxa showed FDR-supported associations with drought, including *Elioraea* and two provisionally designated bacterial groups, WY65 and Ellin6067, which were more abundant under drought, and S*porosarcina*, *Piscibacillus*, and *Paeniclostridium*, which were more abundant under control conditions (Figure S3B). However, no individual ASVs were significant after FDR correction (Figure 3A; Table S4). Among the 34 taxa, 24 exhibited negative log-fold changes (LFCs), indicating higher estimated abundance under control conditions, whereas 10 exhibited positive LFCs, indicating higher estimated abundance under drought (Figure 3B; Table S4). Among SA taxa, several positive drought-associated associations involved bacterial lineages containing members associated with sulfur metabolism (Figure S3A). At the phylum and class levels, Thermodesulfobacteriota (LFC = +1.81, q = 0.0124) and Desulfuromonadia (LFC = +2.63, q = 0.0061), respectively, showed significant positive associations with drought and were the only two SA taxa that also met the ANCOM-BC2 sensitivity criterion. Desulfuromonadales and Desulfuromonadaceae also showed significant positive associations with drought after FDR correction but did not meet the sensitivity criterion (Figure 3B; Figure S3A; Table S4).

**Figure 3.**
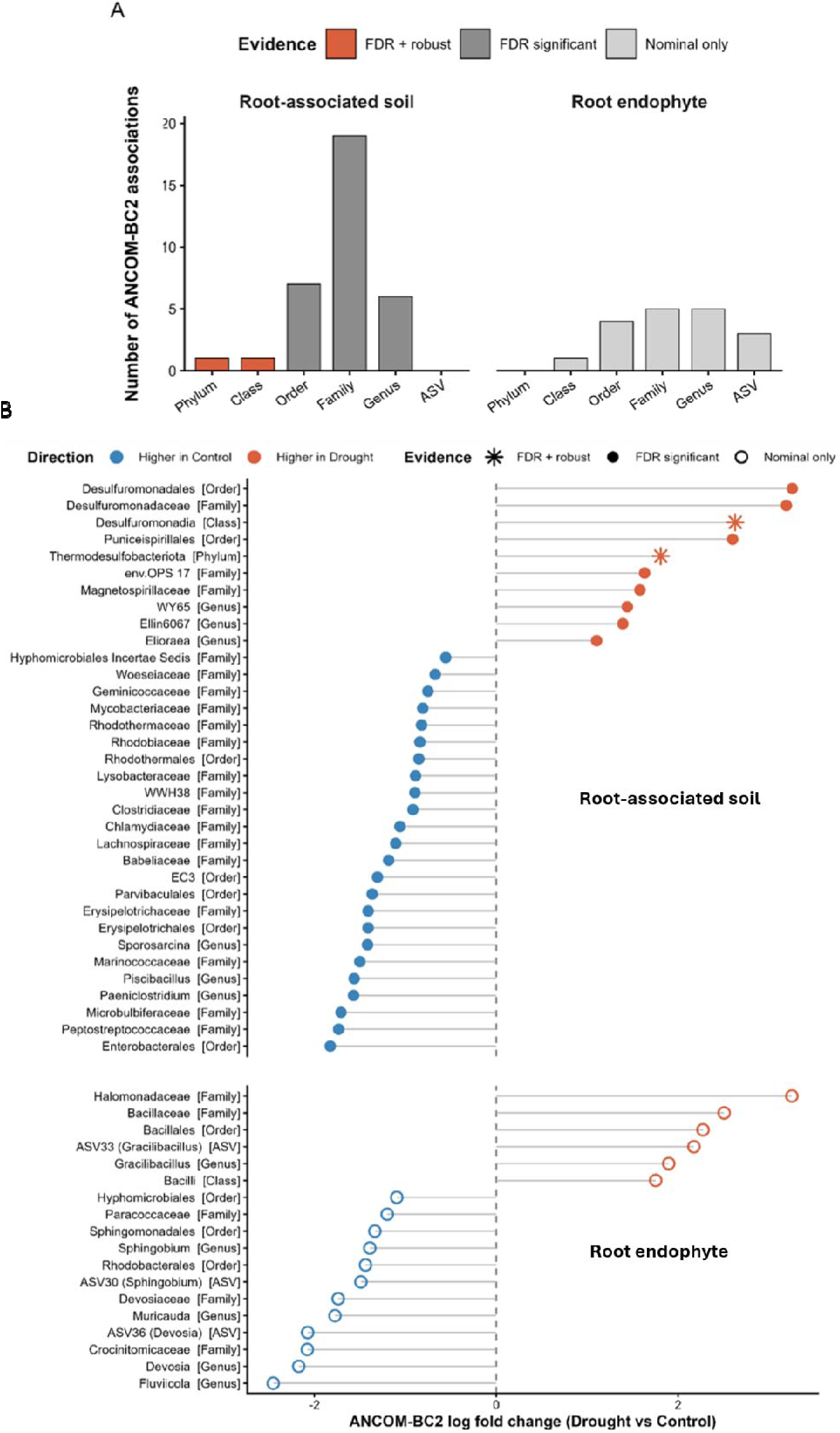
Drought-associated taxonomic patterns in root-associated soil (SA) and root endophytic (RA) bacterial communities. (A) Distribution of ANCOM-BC2 associations across taxonomic ranks (phylum to ASV), classified as sensitivity-robust (q < 0.05, sensitivity criterion met), FDR-significant but sensitivity-nonrobust (q < 0.05, sensitivity criterion not met), or nominally significant (P < 0.05, q ≥ 0.05). (B) Direction and magnitude of ANCOM-BC2 bias-corrected LFCs. Positive and negative LFCs indicate higher estimated abundance under drought and control conditions, respectively. Orange-red and blue indicate drought- and control-associated taxa, respectively. Point symbols distinguish statistical evidence categories, and the vertical dashed line represents no estimated abundance difference (LFC = 0). Analyses were performed separately for SA and RA, using five biological replicates per treatment.

In RA communities, ANCOM-BC2 identified 18 nominal drought-associated taxonomic associations (P < 0.05), comprising one class, four orders, five families, five genera, and three ASVs (Figure 3A; Table S5). Of these, 12 exhibited negative LFCs and six exhibited positive LFCs (Figure 3B). The Bacilli-Bacillales-Bacillaceae-*Gracilibacillus* lineage, including *Gracilibacillus* ASV33, showed consistently positive drought-associated LFC estimates. In contrast, Devosiaceae, *Devosia*, and *Devosia* ASV36 exhibited negative LFCs, corresponding to higher estimated abundance under control conditions. Although *Gracilibacillus* ASV33 had the lowest FDR-adjusted P-value among endophytic ASVs (q = 0.0514), it did not reach the predefined significance threshold. Thus, none of the 18 nominal associations remained significant after FDR correction, and these taxonomic patterns were considered exploratory (Figure 3B; Table S5).

### 3.6 Compartment-dependent differential responses of bacterial genera to drought

Joint ANCOM-BC2 analysis identified five bacterial genera with significant compartment × treatment interactions after FDR correction (Figure 4). Interaction coefficients represented differences in estimated drought-associated log-fold changes between RA and SA communities (RA minus SA), rather than abundance changes within individual compartments.

**Figure 4.**
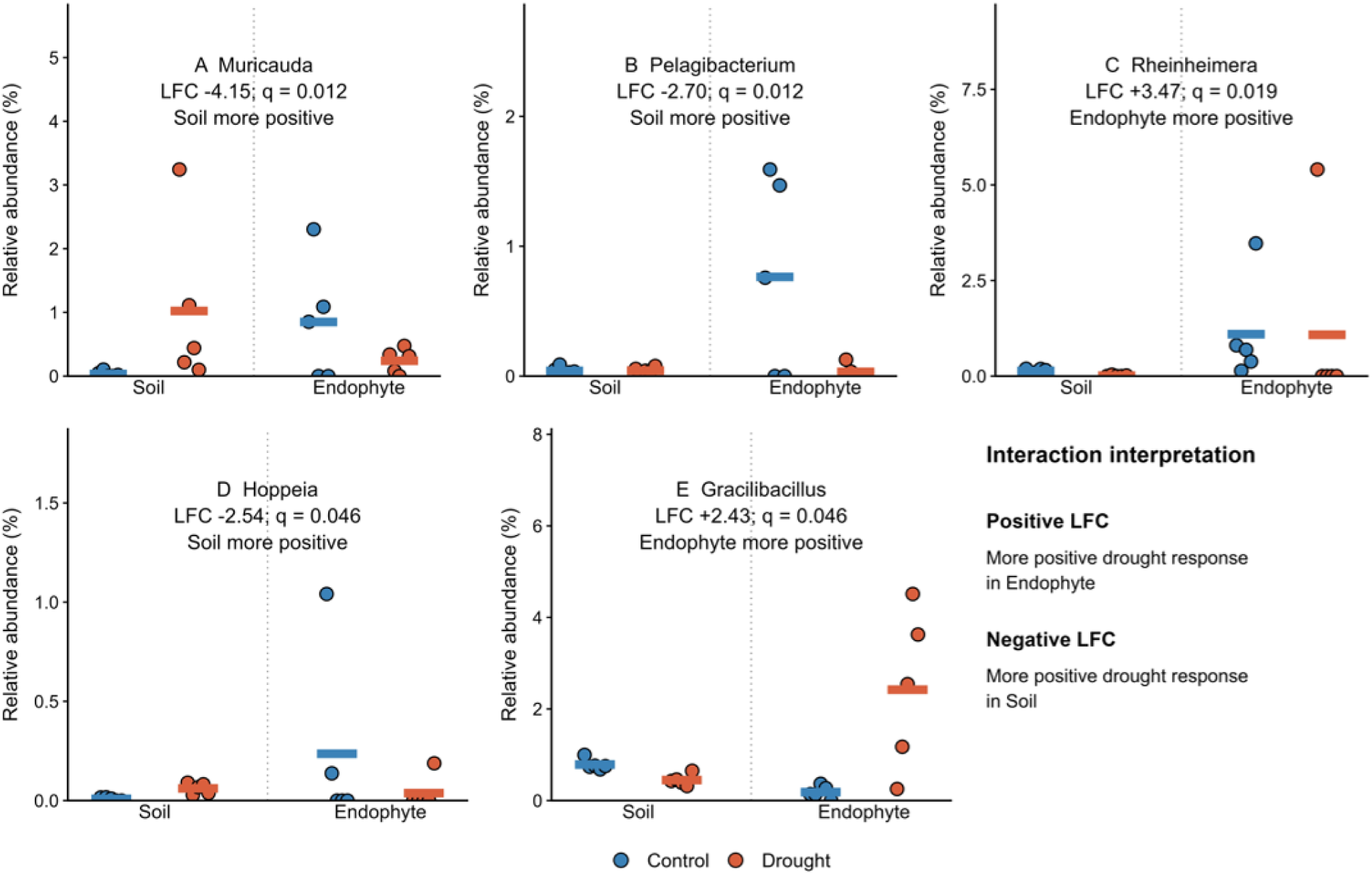
Compartment-dependent bacterial responses to drought in root-associated soil (SA) and root endophytic (RA) communities. Relative abundances of five genera with significant compartment × treatment interactions (ANCOM-BC2, q < 0.05). Points represent biological replicates (n = 5 per group), horizontal bars indicate means, and blue and orange denote control and drought treatments. Interaction LFCs represent drought-response differences between RA and SA (RA − SA); positive values indicate relatively greater responses in RA and negative values in SA.

Three genera exhibited negative interaction coefficients: *Muricauda* (ΔLFC = −4.15, q = 0.012), *Pelagibacterium* (ΔLFC = −2.70, q = 0.012), and *Hoppeia* (ΔLFC = −2.54, q = 0.046), indicating relatively more positive drought-associated responses in SA than in RA. *Muricauda* showed the largest difference in estimated drought responses between compartments.

Conversely, *Rheinheimera* (ΔLFC = +3.47, q = 0.019) and *Gracilibacillus* (ΔLFC = +2.43, q = 0.046) exhibited relatively more positive drought-associated responses in RA than in SA. The *Gracilibacillus* interaction was consistent in direction with its nominal positive drought association in the independent RA analysis, although that association did not remain significant after FDR correction. Nevertheless, none of the five FDR-significant interactions satisfied the ANCOM-BC2 sensitivity criterion

### 3.7 Genus- and class-level bacterial community composition under control and drought conditions

The genus-level chord diagram and class-level heatmap showed marked differences in bacterial composition between SA and RA communities, with additional variation between control and drought treatments (Figure 5A, B). The genus-level chord diagram showed a broader distribution of genera in SA, including *Halomonas*, *Saccharospirillum*, *Marinobacter,* and *Bacillus*, whereas *Photobacterium*, *Thalassospira, Pseudomonas*, and *Streptomyces* contributed prominently to RA communities (Figure 5A). Differences in genus-level relative abundances were also apparent between control and drought treatments, particularly in RA. Gammaproteobacteria dominated RA communities, increasing from 48.5% under control conditions to 65.4% under drought, compared with approximately 7% in SA. In contrast, Alphaproteobacteria decreased from 23.9% to 15.6%, and Actinobacteria from 11.6% to 4.3% in RA. Bacteroidia also declined under drought, although the change was smaller. SA communities, on the other hand, had higher proportions of Bacilli, Acidimicrobiia, Planctomycetes, and Anaerolineae than RA communities.

**Figure 5.**
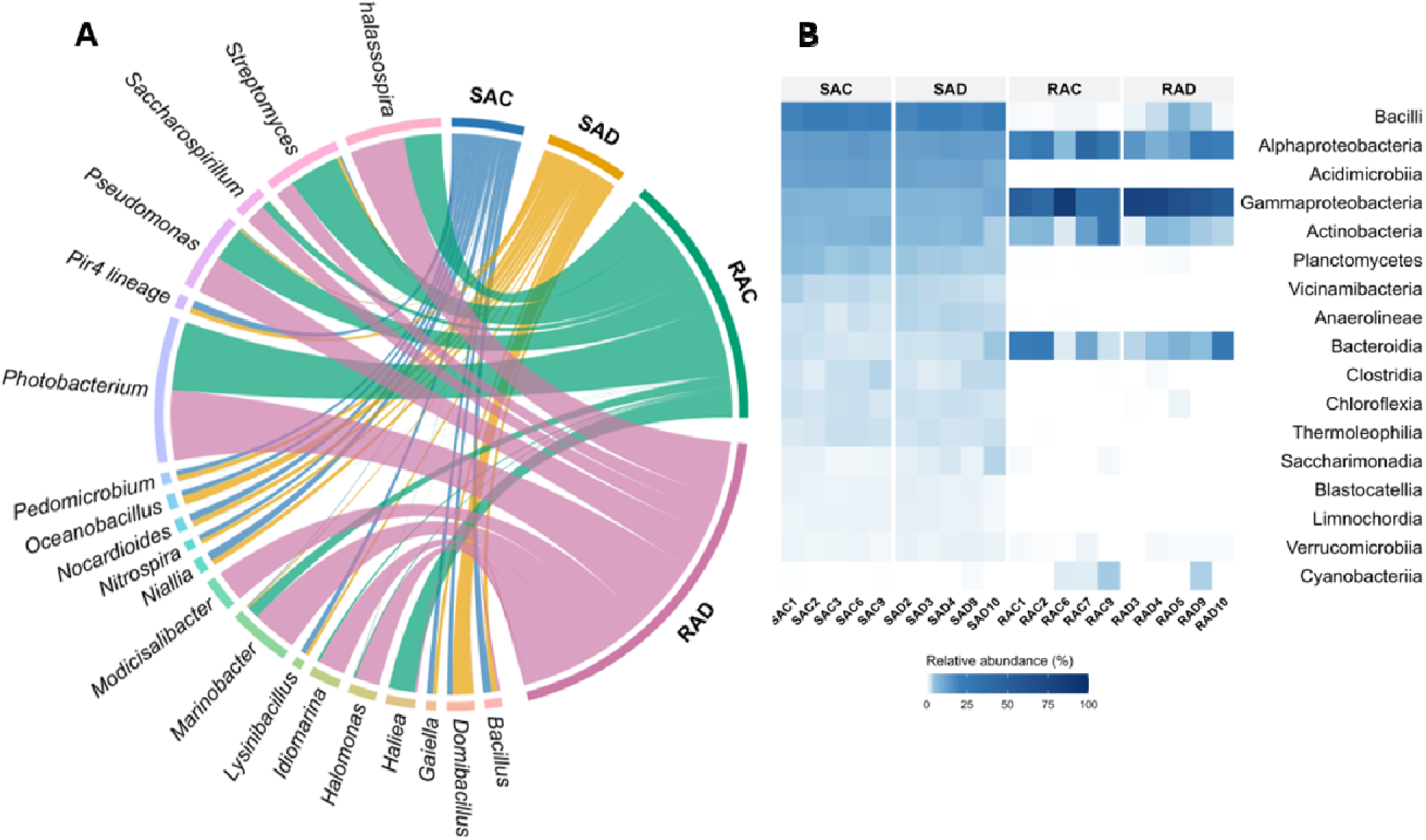
Genus- and class-level composition of root-associated soil and root endophytic bacterial communities under control and drought conditions. (A) Chord diagram showing the mean relative abundances of 20 bacterial genera across root-associated soil control (SAC), root-associated soil drought (SAD), root endophyte control (RAC), and root endophyte drought (RAD). The ten most abundant classified genera were selected from each compartment. Ribbon widths represent their mean relative abundances across five biological replicates per group, calculated relative to the genus-classified fraction without renormalizing the selected genera. (B) Heatmap showing the relative abundances of 17 bacterial classes across individual samples (n = 5 per group). Classes were included if their mean relative abundance reached at least 1% in either compartment. Abundances are expressed as percentages of total cleaned, nonrarefied microbial reads, using a common color scale across all samples without renormalization or row-wise standardization.

Bacilli responded differently across the two compartments. In SA, it accounted for approximately 20% of the bacterial community, with little difference between control and drought treatments. In RA, however, its relative abundance increased from 0.53% to 3.30% under drought. A similar positive association with drought was observed within the Bacilli-Bacillales-Bacillaceae-*Gracilibacillus* lineage, although the increase in RA Bacilli was not significant after FDR correction (P = 0.0247, q = 0.1975; Table S5).

In SA, *Desulfuromonadia* increased from 0.03% under control conditions to 0.50% under drought (Table S4). Unlike Bacilli in RA, this change was statistically significant (ANCOM-BC2: LFC = +2.63, q = 0.0061) and remained supported by the sensitivity analysis.

### 3.8 Contributions of ASV abundance fractions and core microbiome persistence to bacterial community organization

Classifying ASVs as abundant (≥0.1%) or low-abundance (<0.1%) based on their mean relative abundance within each compartment revealed contrasting patterns of community composition and dissimilarity. In SA, only 137 of 10,255 ASVs (1.34%) were classified as abundant, accounting for 29.05% of total relative abundance. The remaining 10,118 low-abundance ASVs (98.66%) collectively accounted for 70.95%. In contrast, 139 of 605 ASVs (22.98%) in RA were abundant and accounted for 87.57% of total relative abundance, while the remaining 466 ASVs (77.02%) accounted for 12.43%. Low-abundance ASVs contributed 82.36% of control-drought Bray-Curtis dissimilarity in SA, compared with 14.59% in RA. These percentages represent contributions to total Bray-Curtis dissimilarity calculated using a common denominator for each sample pair.

After accounting for mean within-treatment dissimilarity, both abundant and low-abundance ASVs in SA showed significant excess between-treatment dissimilarity (0.0300 and 0.0581, respectively; exact permutation tests, FDR-adjusted q = 0.0159 for both). In RA, excess dissimilarity was significant for low-abundance ASVs (0.0024; q = 0.0212), but not for abundant ASVs (0.0300; q = 0.0873).

Core microbiome analysis revealed marked differences in ASV prevalence between compartments (Figure 6A). Using a prevalence threshold of ≥80% across the ten samples in each compartment, SA contained 1,336 persistent-core ASVs (13.03% of 10,255 ASVs), compared with only 11 ASVs (1.82% of 605 ASVs) in RA.

**Figure 6.**
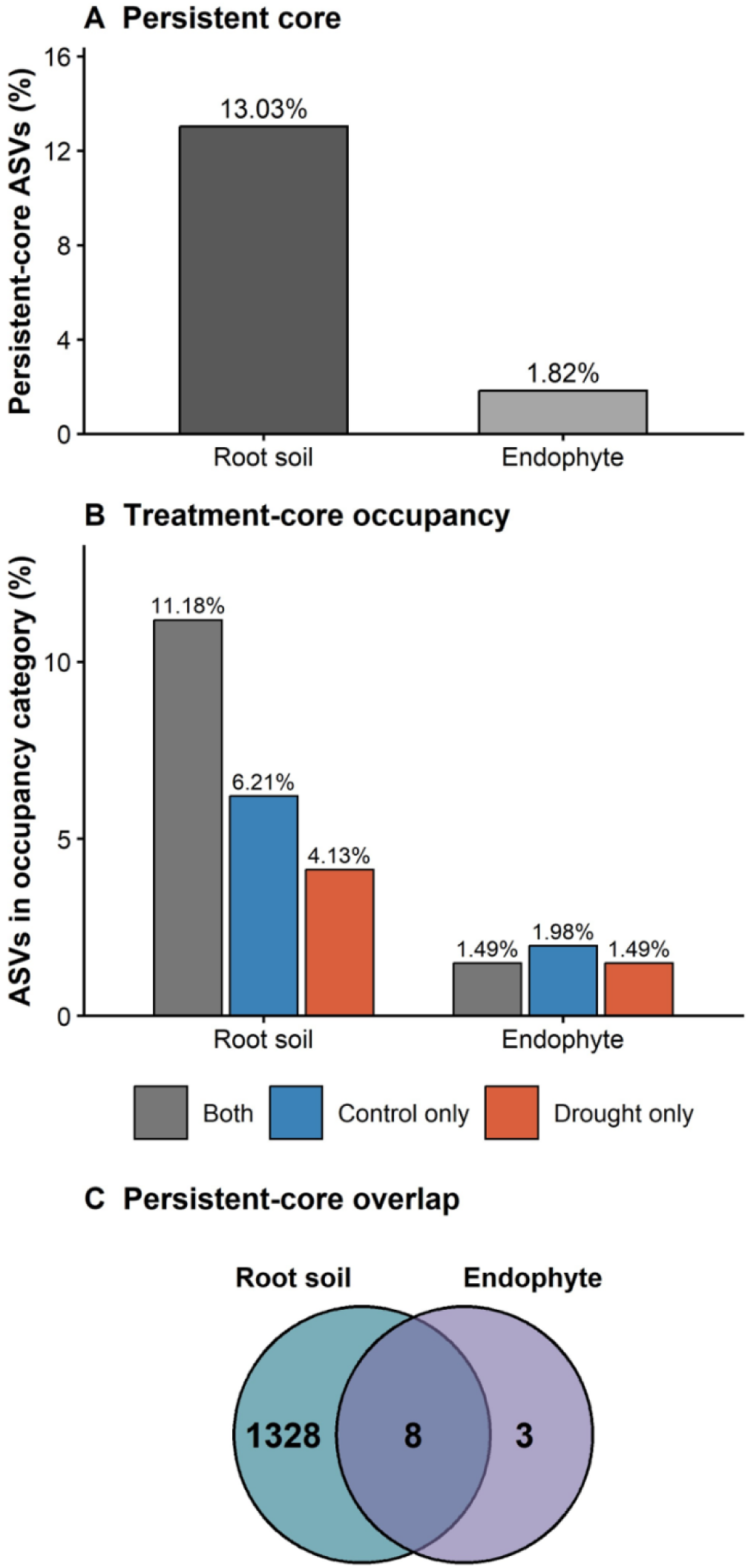
Persistent-core structure and ASV sharing between root-associated soil (SA) and root endophytic (RA) bacterial communities. (A) Percentage of ASVs belonging to the persistent core, defined as those detected in at least 80% of samples within each compartment (≥8/10). (B) Percentage of ASVs belonging to shared and treatment-specific cores, based on their detection in at least four of five biological replicates per treatment. The “Both” category includes ASVs meeting this threshold under both control and drought conditions, while “Control only” and “Drought only” indicate ASVs meeting the threshold in one treatment but not the other. Percentages in both panels are based on the total number of ASVs detected in each compartment. (C) Venn diagram showing the overlap of persistent-core ASVs between SA and RA based on identical nucleotide sequences across the V3-V4 region of the 16S rRNA gene. Eight ASV sequences were shared between compartments, while 1,328 were unique to SA and three to RA.

Treatment-specific core analysis, based on detection in at least four of five biological replicates per treatment, identified 1,147 ASVs shared between the control and drought cores in SA (11.18% of all SA ASVs), along with 637 control-core-only ASVs (6.21%) and 424 drought-core-only ASVs (4.13%) (Figure 6B). The shared treatment-core ASVs accounted for 64.35% of total SA sequencing reads. In RA, nine ASVs (1.49%) were shared between treatment cores, while 12 (1.98%) and nine (1.49%) were restricted to the control and drought cores, respectively.

Comparison of persistent-core ASVs between compartments, based on exact V3-V4 nucleotide-sequence identity, identified eight shared sequences (Figure 6C). These represented 72.73% of the RA persistent core but only 0.60% of the SA persistent core. The remaining sequences comprised 1,328 unique to the SA persistent core and three unique to the RA persistent core. The eight shared sequences included taxonomic assignments to the (Rhizobium) sphaerophysae group, *Devosia*, *Gracilibacillus*, *Shinella*, and *Streptomyces*.

Broader comparisons identified 137 identical V3-V4 sequence types shared between SA and RA under control conditions and 107 under drought, representing 34.16% and 34.52% of the corresponding RA ASV pools, respectively. At the individual-sample level, an average of 46.08% of RA ASVs under control conditions and 42.70% under drought were also detected in the corresponding treatment’s pooled SA community.

Thirty ASVs detected in control SA but absent from control RA were subsequently detected in both compartments under drought. Among these, two ASVs assigned to *Pseudomonas* and one to *Zobellella* occurred in three of five drought-treated RA samples but were absent from all control RA samples. Their mean relative abundances under drought were 0.125%, 1.588%, and 0.179%, respectively. However, these differences in detection frequency were not statistically significant (Fisher’s exact test, P = 0.167 for each ASV).

At the genus level, 295 of 802 assigned SA genera (36.8%) were shared between the control and drought cores, while 64 (8.0%) were control-core-only, 61 (7.6%) were drought-core-only, and 382 (47.6%) were non-core genera (Figure S4A, B). Shared-core genera accounted for 93.1% of genus-assigned reads. Several genera showed differences in occupancy between treatments (Figure S4C). *Desulfopila* and *Desulfocastanea* were absent from control samples but detected in all five drought samples, while *Lujinxingia* and *Desulfosporosinus* were absent from controls but detected in four of five drought samples. Sensitivity analyses using prevalence thresholds of 60%, 80%, and 100% consistently showed that shared-core genera accounted for most genus-assigned reads. Nevertheless, no genus remained significant in the complementary indicator analysis after FDR correction.

### 3.9 Phylogenetic relationships among selected bacterial ASVs from date palm root-associated soil (SA) and root endophytic (RA) communities

For the joint phylogenetic analysis, 68 ASV entries were selected from SA and RA bacterial communities, including differential-abundance candidates, RA ASVs evaluated with ANCOM, and additional contextual ASVs. This targeted selection was intended to examine phylogenetic relationships among selected ASVs rather than to represent the complete bacterial communities. Exact comparisons of V3-V4 16S rRNA gene sequences identified four SA-RA pairs with identical sequences. After removing duplicate sequences, 64 unique sequences were retained for maximum-likelihood phylogenetic reconstruction (Figure 7). The four shared sequence types included two assigned to *Streptomyces*, one to *Sphingobium*, and one to *Devosia*. The two shared *Streptomyces* sequence types exhibited opposite abundance patterns between treatments in the two compartments: their relative abundances were higher under drought in SA but higher under control conditions in RA. In contrast, the shared *Sphingobium* and *Devosia* sequence types showed higher relative abundance under control conditions in both compartments. Nevertheless, none of the individual ASV-level treatment associations remained significant after FDR correction.

**Figure 7.**
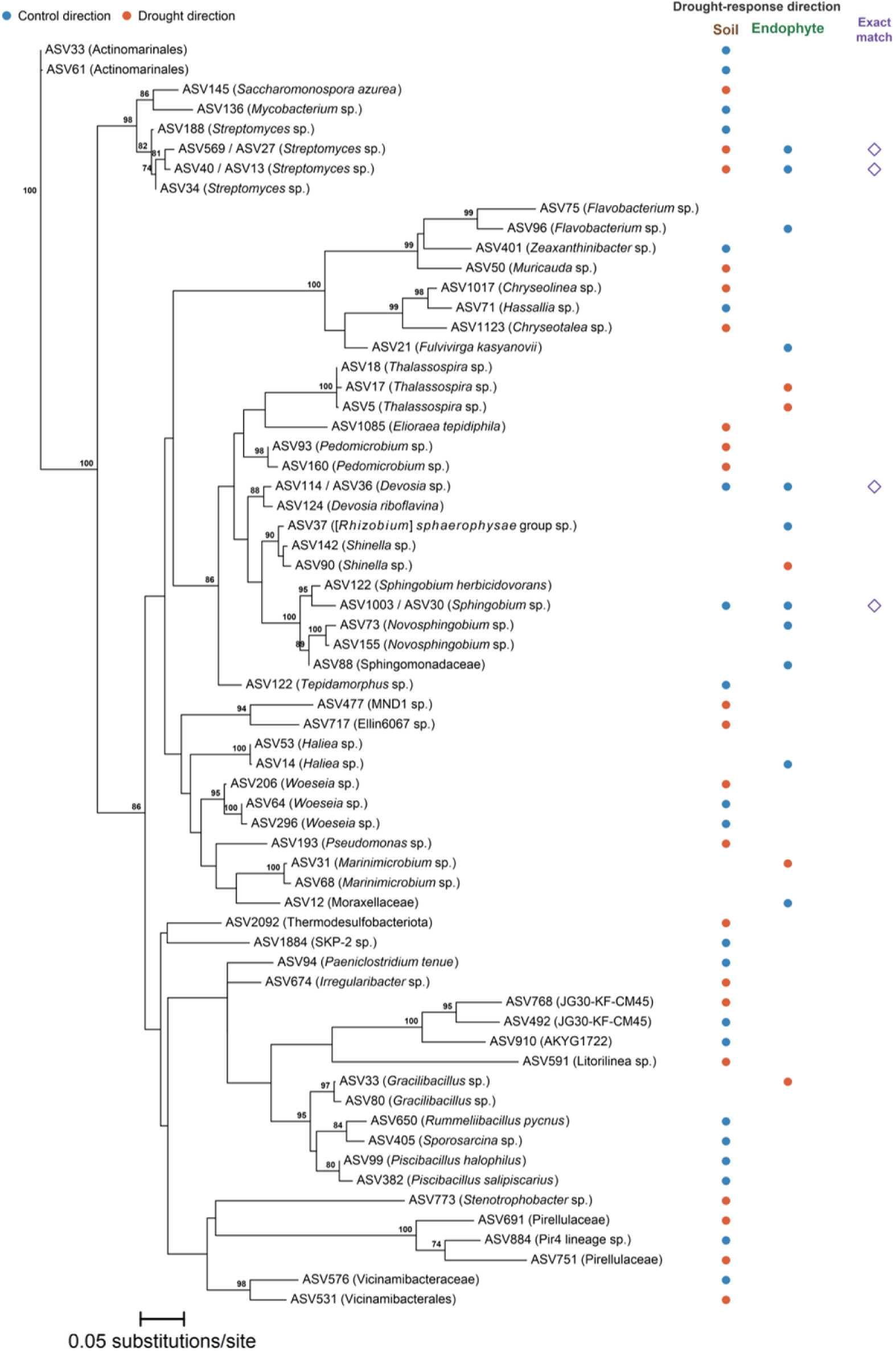
Joint maximum-likelihood phylogeny of selected bacterial 16S rRNA gene ASVs from root-associated soil (SA) and root endophytic (RA) bacterial communities. The phylogenetic tree comprises 64 unique V3-V4 nucleotide sequences representing 68 selected ASVs. Four exact nucleotide-sequence matches between SA and RA ASVs are marked with purple open diamonds. Maximum-likelihood phylogenetic inference was performed using the K80+G4+I nucleotide substitution model with 1,000 bootstrap replicates; only bootstrap support values ≥70% are shown. Blue and orange-red circles indicate higher relative abundance under control and drought conditions, respectively, based on descriptive comparisons rather than statistically significant ASV-level differential abundance.

At the community level, phylogenetic structure varied between SA and RA communities (Figure 8A, B). SA communities showed strong phylogenetic clustering under both treatments, although clustering was significantly weaker under drought. Mean abundance-weighted SES.MPD increased from −12.97 in control samples to −9.03 under drought (exact P = 0.0159; q = 0.0238), while SES.MNTD increased from −16.23 to −12.26 (exact P = 0.0238; q = 0.0238). In RA, phylogenetic clustering was less pronounced, and neither index changed significantly under drought (q ≥ 0.3810). A significant compartment × treatment interaction was detected for SES.MNTD (interaction effect = +4.90; P = 0.00457; q = 0.00913), but not for SES.MPD (P = 0.0587), indicating that the response of nearest-taxon phylogenetic structure to drought differed between compartments.

**Figure 8.**
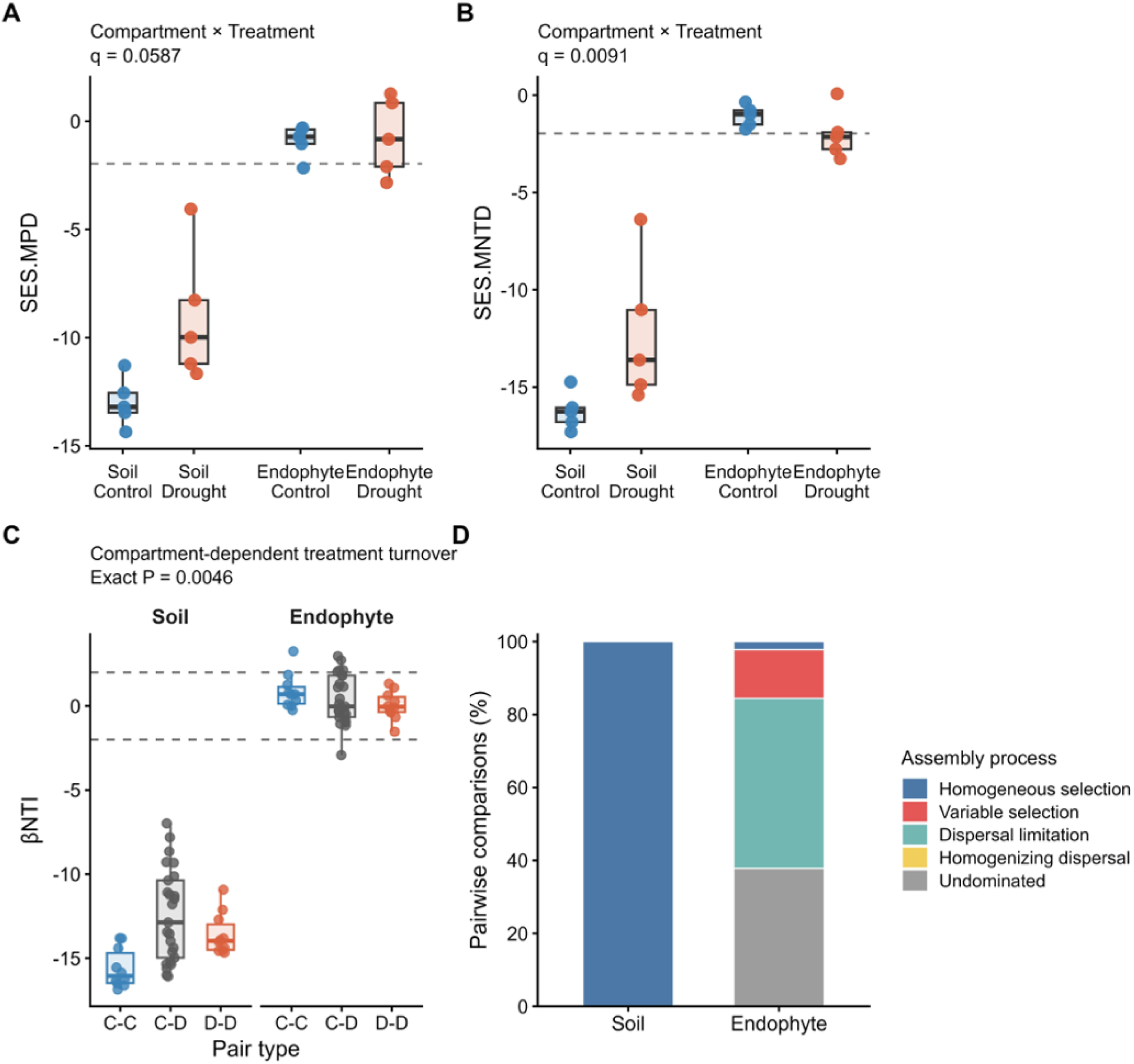
Phylogenetic structure, turnover, and inferred assembly processes in root-associated soil (SA) and root endophytic (RA) bacterial communities under control and drought conditions. (A, B) Standardized effect sizes of mean pairwise phylogenetic distance (SES.MPD) and mean nearest-taxon distance (SES.MNTD), respectively; dashed lines indicate the phylogenetic clustering threshold (−1.96). (C) Beta nearest-taxon index (βNTI) distributions for control-control, control-drought, and drought-drought comparisons; dashed lines indicate thresholds of ±2. (D) Proportions of pairwise comparisons assigned to five assembly-process categories using βNTI and, where |βNTI| ≤ 2, RCBray. Each compartment included five biological replicates per treatment.

Phylogenetic turnover analysis showed consistently negative βNTI values in SA, averaging −15.61 for control-control, −12.44 for control-drought, and −13.57 for drought-drought comparisons (Figure 8C). βNTI values were significantly less negative between treatments than within treatments (ΔβNTI = +2.15; P = 0.00794; q = 0.0159). In RA, mean βNTI values were closer to zero, and the corresponding treatment-associated turnover contrast was not significant (ΔβNTI = −0.063; P = 0.8095). For assembly-process classification, RCBray was applied to the 38 RA pairwise comparisons with |βNTI| ≤ 2. All 45 SA comparisons had βNTI < −2 and were therefore classified as homogeneous selection without requiring RCBray analysis (Figure 8D). Among RA comparisons, dispersal limitation was the most frequent classification (21 comparisons; 46.67%), followed by undominated processes (17; 37.78%), variable selection (6; 13.33%), and homogeneous selection (1; 2.22%). No comparisons were classified as homogenizing dispersal.

A separate phylogenetic analysis examined the 1,590 SA ASVs evaluated using ANCOM-BC2. Of these, 273 showed nominal treatment associations (P < 0.05), including 97 associated with drought and 176 with control conditions, although none remained significant after FDR correction. The nominally control-associated ASVs were significantly phylogenetically clustered (SES.MPD = −4.045; P = 0.0001), whereas the drought-associated ASVs showed no significant clustering (SES.MPD = +1.340; P = 0.9092). The difference in MPD between the two groups was significant (ΔMPD = 0.0334; P = 0.0028). Only three RA ASVs showed nominal treatment associations, which was insufficient for a comparable phylogenetic clustering analysis.

### 3.10 Drought effects on predicted microbial functions and taxonomic contributors

The results revealed that FAPROTAX annotation coverage differed between SA and RA bacterial communities. In SA, 1,694 of 10,255 ASVs (16.52%) were assigned to at least one FAPROTAX functional category, collectively accounting for 21.16% of microbial sequencing reads. In RA, 248 of 605 ASVs (40.99%) were assigned, accounting for 66.67% of microbial reads. When examined separately by treatment, the proportions of reads associated with functionally annotated ASVs were 19.39% and 23.00% in control and drought-treated SA communities, respectively, compared with 60.62% and 70.59%, respectively, in the corresponding RA communities.

Drought was significantly associated with differences in the composition of FAPROTAX-inferred functional profiles in SA (PERMANOVA R² = 0.4210, pseudo-F = 5.817, exact P = 0.00794), with no significant difference in multivariate dispersion (PERMDISP P = 0.1106). In contrast, RA communities showed no statistically significant treatment-associated difference in the composition of inferred functional profiles (R² = 0.0778, pseudo-F = 0.675, P = 0.5794) or dispersion (P = 0.1092).

Of the 54 predicted functional categories detected in SA, nine differed significantly between treatments after false discovery rate (FDR) correction (Figure 9A; Table S6; exact P = 0.00794, q = 0.0476 for each). Six categories showed higher predicted relative abundances under drought: aerobic chemoheterotrophy, chemoheterotrophy, sulfate respiration, respiration of sulfur compounds, dark oxidation of sulfur compounds, and dark thiosulfate oxidation. Three categories, chitinolysis, cellulolysis, and xylanolysis, had higher predicted relative abundances under control conditions.

**Figure 9.**
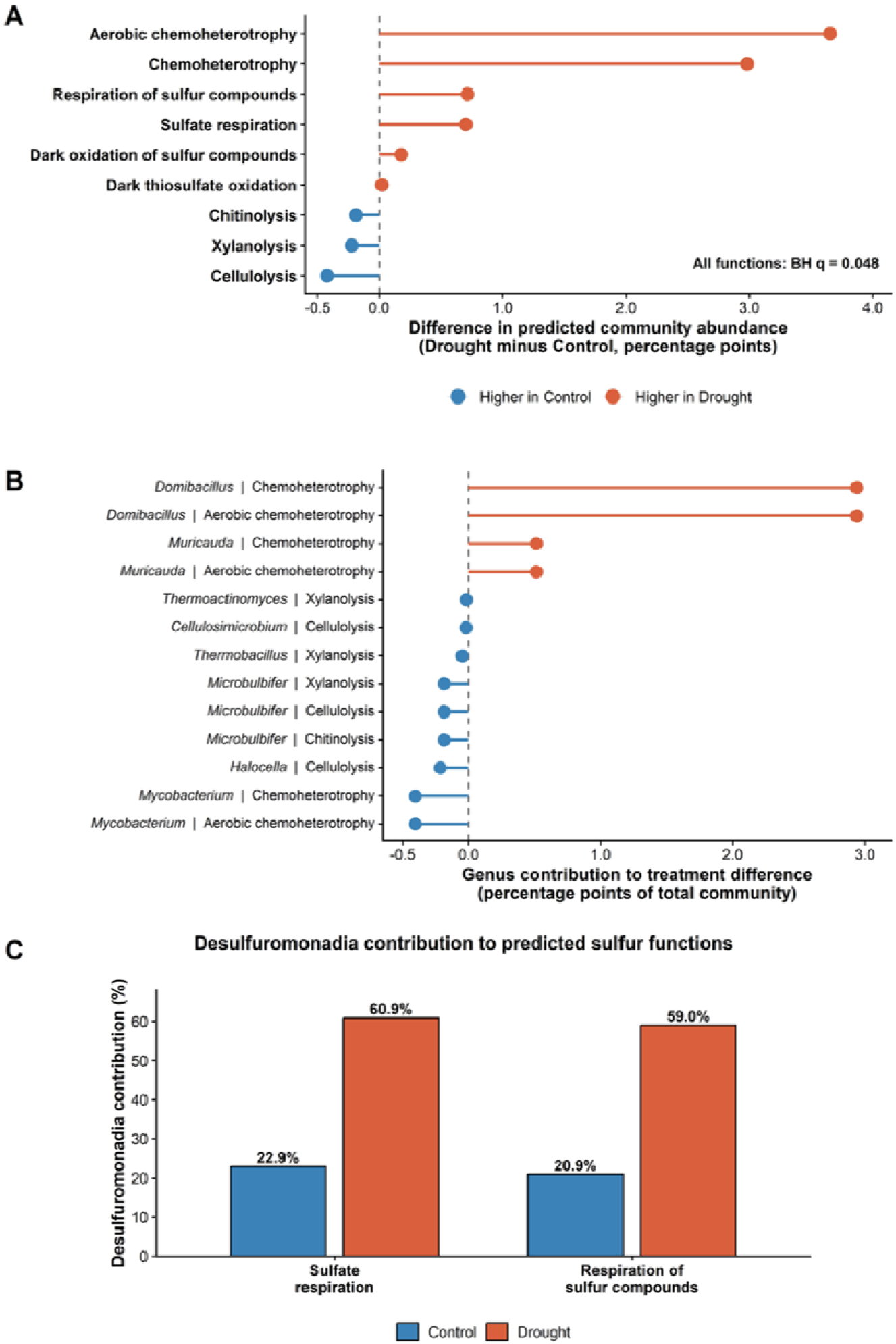
Drought-associated changes in predicted microbial functions and taxonomic contributors in root-associated soil (SA). Functions were inferred using FAPROTAX v1.2.12 from organelle-filtered, nonrarefied 16S rRNA ASV data (n = 5 per treatment). (A) Nine functions differed significantly between treatments (exact permutation P = 0.00794; q = 0.0476), expressed as percentage-point changes in total cleaned reads (drought − control). (B) Descriptive genus-level contributions to five significant non-sulfur functional changes, without independent significance testing. (C) *Desulfuromonadia* contributions to predicted sulfate respiration and sulfur-compound respiration, expressed as percentages of reads assigned to each function. Blue and orange-red indicate control- and drought-associated directions, respectively.

Taxonomic decomposition of five significant non-sulfur FAPROTAX functional categories identified several genera that contributed to these differences (Figure 9B). *Domibacillus* was the largest contributor to drought-associated increases in predicted aerobic chemoheterotrophy and chemoheterotrophy, accounting for approximately +2.94 percentage points in each category.

*Muricauda* also contributed positively, whereas *Mycobacterium* contributed in the opposite direction. Among predicted functional categories with higher relative abundances under control conditions, *Microbulbifer* accounted for the entire taxonomically mapped chitinolysis signal and contributed substantially to predicted cellulolysis and xylanolysis. *Halocella* contributed to predicted cellulolysis, while *Thermobacillus*, *Thermoactinomyces*, and *Cellulosimicrobium* made smaller contributions.

Sulfur-associated FAPROTAX-inferred functional profiles also differed between treatments (Figure 9A, C). *Desulfuromonadia* contributed substantially to drought-associated increases in the relative abundances of ASVs assigned to sulfate respiration and respiration of sulfur compounds. Its share of reads assigned to predicted sulfate respiration rose from 22.9% under control conditions to 60.9% under drought, and its contribution to predicted respiration of sulfur compounds increased from 20.9% to 59.0%. Based on pooled functional reads, *Desulfuromonadia* accounted for approximately 68.4% and 67.2% of the corresponding drought-associated increases, respectively.

Among RA communities, 52 FAPROTAX functional categories were assigned, but none differed significantly between treatments after FDR correction. Two categories showed nominal associations with drought. The relative abundance assigned to predicted hydrocarbon degradation was higher under drought (14.22%) than under control conditions (3.85%) (exact P = 0.0317, q = 1.000), whereas the FAPROTAX category labeled “invertebrate parasites” was not detected in control samples but was detected in four of five drought-treated samples, with a mean relative abundance of 1.72% (P = 0.0476, q = 1.000). Neither association was FDR-significant.

In RA communities, the relative abundances of ASVs assigned to predicted aerobic chemoheterotrophy and chemoheterotrophy were numerically lower under drought, changing from 54.28% to 46.57% and from 60.06% to 56.37%, respectively. Neither difference was statistically significant (P = 0.6032 and 0.8254, respectively; q = 1.000 for both). ASVs assigned to predicted sulfate respiration and respiration of sulfur compounds occurred at very low mean relative abundances under control conditions (approximately 0.0298%) and were not detected under drought (P = 1.000, q = 1.000 for both).

## 5. Discussion

Drought affected bacterial community organization differently in SA and RA compartments, supporting a compartment-dependent response involving community composition, phylogenetic structure, ecological assembly, and predicted functional potential. These changes occurred without a significant overall decline in alpha diversity, indicating that stable within-sample diversity does not necessarily reflect ecological resilience. Similar drought-associated microbial restructuring has been reported in rice and sorghum (53, 54), while studies of date palm have demonstrated distinct root-associated bacterial assemblages across oasis soils and under saline irrigation (20).

Drought also altered the physicochemical environment of SA, reducing soil pH from 7.47 to 7.27 and increasing Na, K, Ca, and Mg concentrations. These changes may influence bacterial distributions through altered nutrient availability, ionic conditions, and physiological constraints, consistent with the importance of soil pH in structuring bacterial communities (55). Reduced soil moisture may further restrict substrate diffusion and nutrient accessibility. However, EC did not increase significantly after FDR correction, so the higher cation concentrations should not be interpreted as evidence of increased overall salinity. These physicochemical changes represent potential contributors to microbial restructuring, although their causal roles remain unresolved.

Community analyses revealed contrasting responses between compartments. In SA, drought was associated with significant differences in Bray-Curtis composition, ASV membership, and weighted UniFrac structure. However, increased multivariate dispersion accompanied the Bray-Curtis and weighted UniFrac results, indicating that the PERMANOVA findings may reflect both treatment-associated separation and greater community heterogeneity. In RA, Jaccard dissimilarity detected significant changes in ASV membership, whereas Bray-Curtis and weighted UniFrac analyses did not identify significant treatment effects. Thus, drought influenced the occurrence of endophytic bacterial sequence types more clearly than their abundance-weighted composition. The compartment-by-treatment interaction further supported different compositional responses, although dispersion differences complicate interpretation. Similar compartment-specific patterns in rice highlight the importance of distinguishing bacterial membership from abundance structure (53).

The pronounced taxonomic differentiation between SA and RA suggests that external soil and internal root tissues provide distinct microbial habitats, which was evident at both genus and class levels, with a broader distribution of genera in SA and greater representation of Gammaproteobacteria in RA. Comparable compartmentalization has been documented in Arabidopsis and rice (56, 57). Drought may therefore affect bacterial lineages differently according to their exposure to soil drying, nutrient availability, and host-associated conditions. Although five genus-level compartment-by-treatment interactions were FDR-significant, none passed the ANCOM-BC2 sensitivity criterion, limiting confidence in these specific responses. The contrasting descriptive patterns of Actinobacteria and Gammaproteobacteria in RA also differed from the Actinobacteria enrichment reported in drought-stressed rice and sorghum (53, 54). Such variation suggests that microbial drought responses are not necessarily conserved across plant species (58). Importantly, low-abundance ASVs contributed substantially to SA community differentiation, mainly through their combined relative abundance rather than unusually large effects of individual rare taxa.

Core microbiome and sequence-sharing analyses provided further evidence of differentiation across the soil-root interface. RA contained a considerably smaller persistent core than SA, while most persistent endophytic-core ASVs had identical V3-V4 sequence counterparts in the soil core. This asymmetric sharing is consistent with the root interior supporting a restricted subset of bacterial sequence types present in surrounding soil, potentially reflecting habitat-associated filtering (20).

Persistent and peripheral assemblages may contribute differently to community organization, with consistently detected members coexisting alongside more variable populations (59). However, differences in richness and sequencing coverage may also influence estimated core sizes and overlap. Moreover, identical short 16S rRNA sequences cannot establish strain identity, microbial transmission, or active recruitment. The contrasting abundance patterns of shared ASVs across compartments remain exploratory because no individual ASV association survived FDR correction. Nevertheless, these observations indicate that SA and RA remain compositionally distinct despite sharing bacterial sequence types.

Phylogenetic analyses revealed additional differences in bacterial community organization. SA maintained strong phylogenetic clustering under drought, although clustering decreased, while βNTI-RCBray analyses continued to indicate predominantly homogeneous selection. This suggests that drought can alter phylogenetic relationships among community members without changing the dominant inferred assembly-process classification. RA exhibited weaker clustering and more heterogeneous assembly classifications, indicating a potentially different balance of ecological processes within internal root tissues. Abundance-weighted βMNTD was used for SA, whereas unweighted βMNTD was used for RA because of its lower sequencing depth, reduced richness, and uneven abundance distributions. Consequently, βNTI estimates were interpreted within compartments rather than compared directly. The significant compartment-dependent response in nearest-taxon structure, but not mean pairwise phylogenetic distance, suggests that drought-related changes were more apparent among closely related lineages. These interpretations follow the null-model framework of J. C. Stegen et al. (50), but remain dependent on its assumptions. The shared initial soil source may also have contributed to consistently negative SA βNTI values. Furthermore, phylogenetic clustering does not independently demonstrate environmental filtering, and processes governing entry into roots may differ from those governing turnover among established endophytes. Predicted functional profiles suggested changes in the metabolic potential of SA bacterial communities, particularly increased representation of chemoheterotrophy- and sulfur-associated categories and reduced representation of functions related to complex organic substrate degradation. The sensitivity-robust drought association of *Desulfuromonadia* was consistent with its contribution to predicted sulfate respiration and respiration of sulfur compounds. This lineage accounted for approximately 68.4% and 67.2% of the corresponding increases in pooled functional reads, respectively, but did not contribute to predicted sulfur oxidation categories. Sulfur-transforming microorganisms participate in processes affecting microbial energy metabolism and sulfur availability (60, 61). Sulfur is also essential for plant amino acid synthesis and redox regulation (62), although sulfate reduction does not necessarily benefit plants, and sulfide accumulation can be harmful (63). Anaerobic microsites may persist within drying soil aggregates, potentially supporting sulfur-associated bacteria despite increased overall soil aeration.

These functional patterns require cautious interpretation. FAPROTAX provides taxonomically inferred functional potential rather than direct evidence of functional genes, gene expression, or metabolic activity. Its limited taxonomic coverage and potentially overlapping functional assignments further constrain interpretation (52, 64, 65). No predicted functional category in RA remained significant after FDR correction, but this does not establish functional stability or a statistically different functional response between compartments. Functional genomics, transcriptomics, and direct metabolic measurements are needed to determine whether the predicted changes reflect altered carbon or sulfur cycling.

The comparatively limited abundance-weighted response in RA may partly reflect the physiological environment maintained within date palm roots. Root accumulation of organic solutes during drought acclimation contributes to osmotic adjustment (66), potentially buffering internal microbial habitats against external water limitation. Conversely, selected date palm endophytes can improve plant growth during drought (67). These observations suggest possible interactions between host acclimation and endophytic communities (68), although neither buffering nor beneficial microbial activity was directly demonstrated here.

Overall, the findings support compartment-dependent drought responses involving bacterial composition, core persistence, phylogenetic organization, inferred assembly processes, and functional potential. Interpretation is constrained by the small sample size, lower RA sequencing depth, and absence of unplanted soil controls, which prevents separation of direct soil-drying effects from plant-mediated influences. Nevertheless, the integration of these analyses identifies distinct but connected microbial habitats and provides a basis for investigating how root-associated bacteria contribute to date palm adaptation under water limitation.

## Supporting information

Figure S1. Rarefaction curves of taxonomic and phylogenetic alpha diversity in SA and RA prokaryotic communities. Rarefaction curves show observed ASV

Table S6. FAPROTAX-predicted bacterial functional profiles and drought-associated differences in SA. Summary of taxonomically inferred functional categories and their drought-associated differences in SA bacterial communities. Functional assignments represent predicted ecological potential based on taxonomic identity rather than directly measured metabolic activity.

Table S1. Sequencing quality, read processing, and ASV recovery in SA and RA prokaryotic communities under control and drought conditions. Summary of sequencing quality metrics, read-processing outcomes, and ASV recovery across biological replicates and experimental groups.

Table S2. Complete ASV sequences, taxonomic assignments, and nonrarefied read counts for SA bacterial communities under control and drought conditions. The table includes 10,255 ASVs, their nucleotide sequences, SILVA 138.2 taxonomic assignments from kingdom to genus, read counts across five control and five drought samples, total read counts, and ASV prevalence.

Table S3. Complete ASV sequences, taxonomic assignments, and nonrarefied read counts for RA bacterial communities under control and drought conditions. The table includes 605 ASVs, their nucleotide sequences, sequence lengths, SILVA 138.2 taxonomic assignments from kingdom to species where available, read counts across five control and five drought samples, total read counts, and ASV prevalence.

Table S4. Differential abundance of bacterial taxa in SA under drought. ANCOM-BC2 results across phylum, class, order, family, genus, and ASV ranks, including taxonomic identity, bias-corrected LFC, standard error, nominal P value, FDR-adjusted q value, and sensitivity classification. Positive LFCs indicate higher estimated abundance under drought relative to control. FDR-supported associations were defined by q < 0.05.

Table S5. Differential abundance of bacterial taxa in RA under drought. ANCOM-BC2 results across phylum, class, order, family, genus, and ASV ranks, including taxonomic identity, bias-corrected LFC, standard error, nominal P value, FDR-adjusted q value, and sensitivity classification. Nominal associations (P < 0.05) are retained for exploratory interpretation; however, no taxon met the FDR threshold of q < 0.05.

## Data availability

The sequencing data generated in this study have been deposited in the NCBI Sequence Read Archive (SRA) under BioProject accession number PRJNA1437387.

## Author contributions

M.W.Y.: Conceptualization, methodology, formal analysis, supervision, writing – original draft, and writing – review and editing. A.M.A.: Investigation, data collection, and writing – review and editing. A.A.: Writing – review and editing.

## Conflict of interest

The authors declare no conflicts of interest.

## Acknowledgment

The authors acknowledge the financial support provided by the College of Science, Sultan Qaboos University, Oman, through an internal research grant awarded to M.W.Y. (Grant No. IG/SCI/BIOL/24/03).

## Notes

### Competing Interest Statement

The authors have declared no competing interest.

