## Supplementary figures and images for "Contrasting drought responses of rhizospheric and endophytic bacterial communities reveal distinct ecological assembly patterns in date palm"

### Figure S1. Rarefaction curves of taxonomic and phylogenetic alpha diversity in SA and RA prokaryotic communities. Rarefaction curves show observed ASV

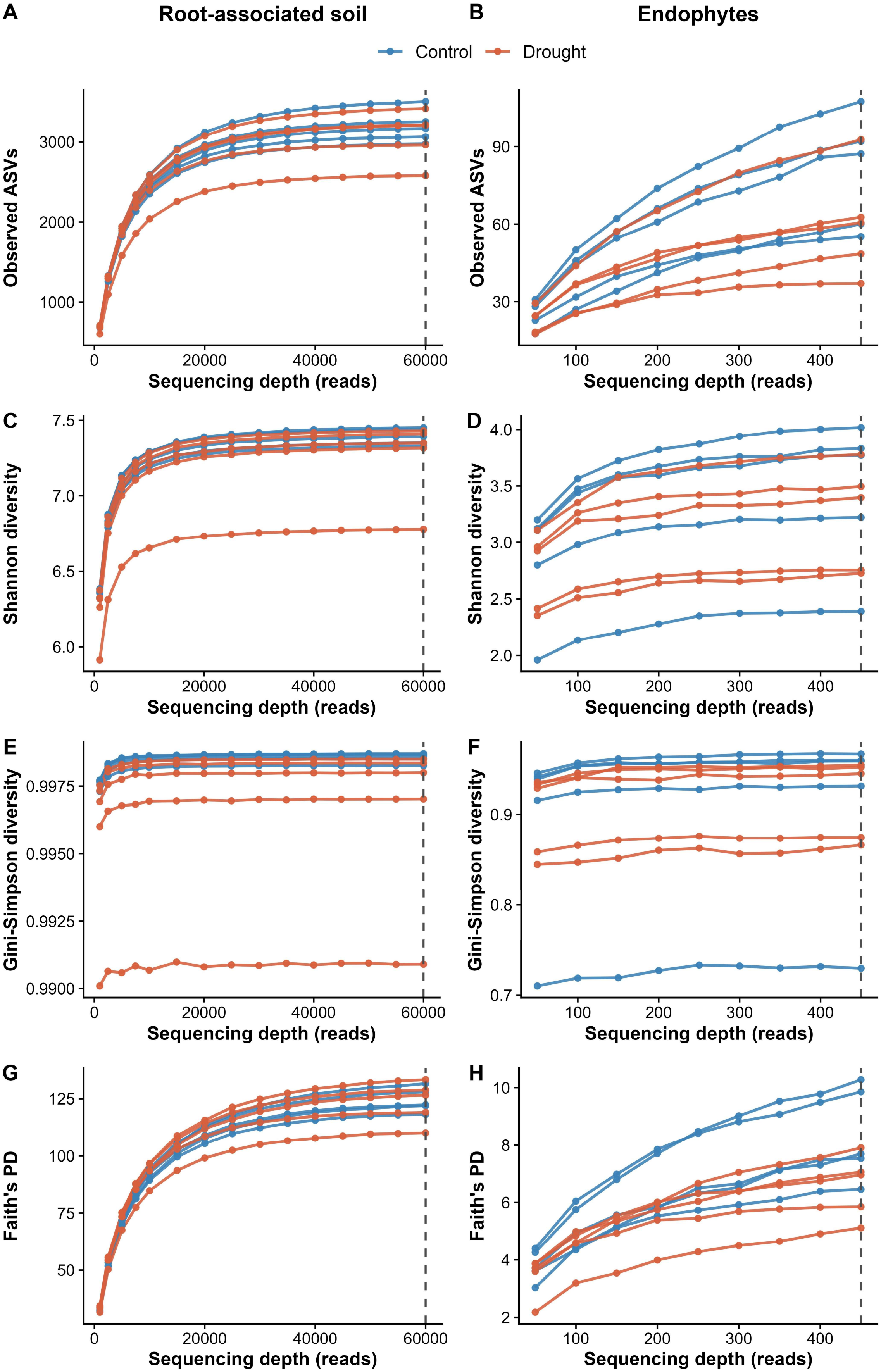

A
Root-associated soil
B
Endophytes
Control
Drought
Observed ASVs
3000
2000
1000
0
20000
40000
60000
Sequencing depth (reads)
Observed ASVs
90
60
30
100
200
300
400
Sequencing depth (reads)
C
Shannon diversity
7.5
7.0
6.5
6.0
0
20000
40000
60000
Sequencing depth (reads)
D
Shannon diversity
4.0
3.5
3.0
2.5
2.0
100
200
300
400
Sequencing depth (reads)
E
Gini-Simpson diversity
0.9975
0.9950
0.9925
0.9900
0
20000
40000
60000
Sequencing depth (reads)
F
Gini-Simpson diversity
0.9
0.8
0.7
100
200
300
400
Sequencing depth (reads)
G
Faith's PD
125
100
75
50
0
20000
40000
60000
Sequencing depth (reads)
H
Faith's PD
10
8
6
4
2
100
200
300
400
Sequencing depth (reads)


Figure S1

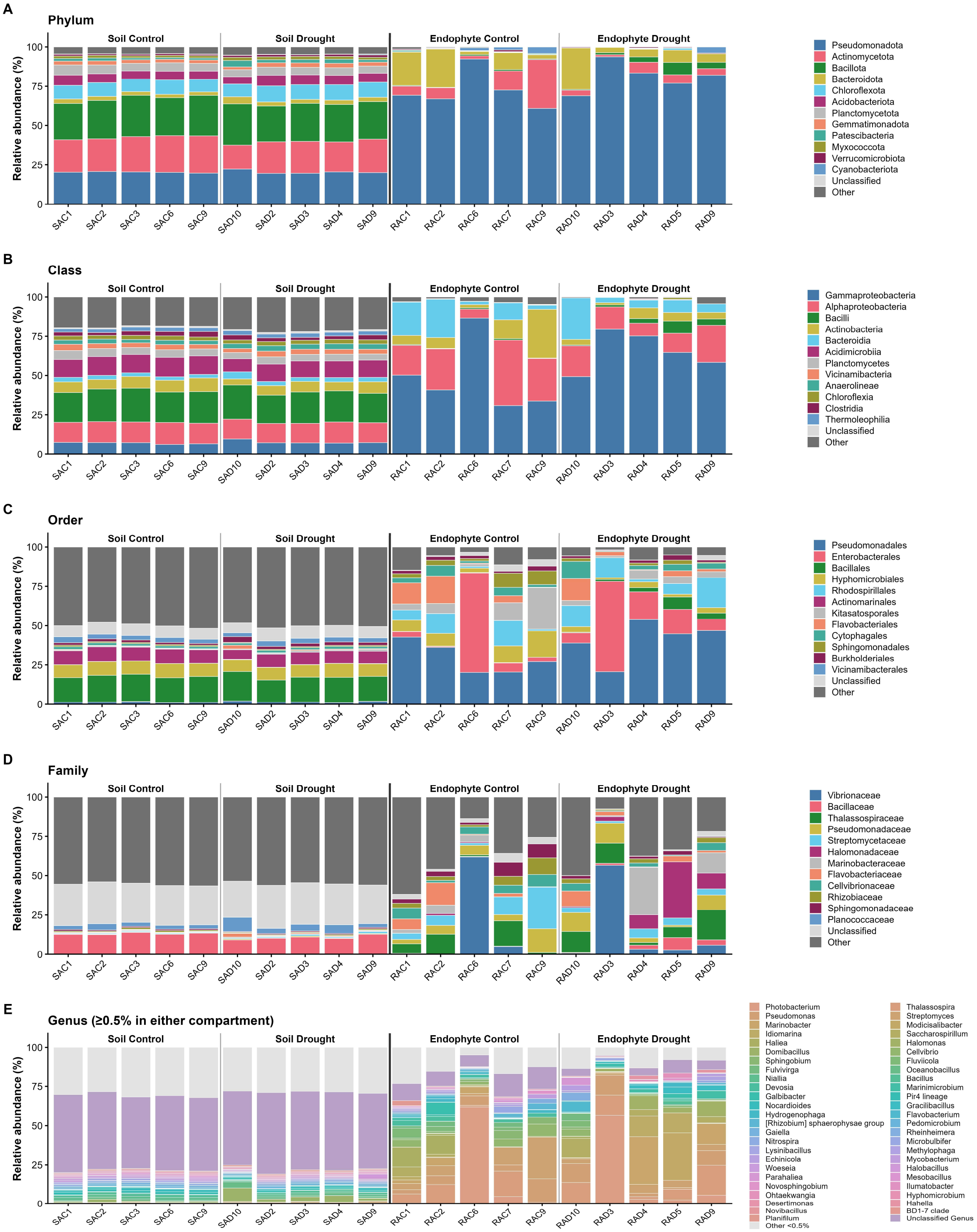

A
Phylum
Soil Control
Soil Drought
Endophyte Control
Endophyte Drought
Relative abundance (%)
100
75
50
25
0
SAC1 SAC2 SAC3 SAC6 SAC9 SAD10 SAD2 SAD3 SAD4 SAD9 RAC1 RAC2 RAC6 RAC7 RAC9 RAD10 RAD3 RAD4 RAD5 RAD9
Pseudomonadota
Actinomycetota
Bacillota
Bacteroidota
Chloroflexota
Acidobacteriota
Planctomycetota
Gemmatimonadota
Patescibacteria
Myxococcota
Verrucomicrobiota
Cyanobacteriota
Unclassified
Other
B
Class
Soil Control
Soil Drought
Endophyte Control
Endophyte Drought
Relative abundance (%)
100
75
50
25
0
SAC1 SAC2 SAC3 SAC6 SAC9 SAD10 SAD2 SAD3 SAD4 SAD9 RAC1 RAC2 RAC6 RAC7 RAC9 RAD10 RAD3 RAD4 RAD5 RAD9
Gammaproteobacteria
Alphaproteobacteria
Bacilli
Actinobacteria
Bacteroidia
Acidimicrobiia
Planctomycetes
Vicinamibacteria
Anaerolineae
Chloroflexia
Clostridia
Thermoleophilia
Unclassified
Other
C
Order
Soil Control
Soil Drought
Endophyte Control
Endophyte Drought
Relative abundance (%)
100
75
50
25
0
SAC1 SAC2 SAC3 SAC6 SAC9 SAD10 SAD2 SAD3 SAD4 SAD9 RAC1 RAC2 RAC6 RAC7 RAC9 RAD10 RAD3 RAD4 RAD5 RAD9
Pseudomonadales
Enterobacterales
Bacillales
Hyphomicrobiales
Rhodospirillales
Actinomarinales
Kitasatosporales
Flavobacteriales
Cytophagales
Sphingomonadales
Burkholderiales
Vicinamibacterales
Unclassified
Other
D
Family
Soil Control
Soil Drought
Endophyte Control
Endophyte Drought
Relative abundance (%)
100
75
50
25
0
SAC1 SAC2 SAC3 SAC6 SAC9 SAD10 SAD2 SAD3 SAD4 SAD9 RAC1 RAC2 RAC6 RAC7 RAC9 RAD10 RAD3 RAD4 RAD5 RAD9
Vibrionaceae
Bacillaceae
Thalassospiraceae
Pseudomonadaceae
Streptomycetaceae
Halomonadaceae
Marinobacteraceae
Flavobacteriaceae
Cellvibrionaceae
Rhizobiaceae
Sphingomonadaceae
Planococcaceae
Unclassified
Other
E
Genus (≥0.5% in either compartment)
Soil Control
Soil Drought
Endophyte Control
Endophyte Drought
Relative abundance (%)
100
75
50
25
0
SAC1 SAC2 SAC3 SAC6 SAC9 SAD10 SAD2 SAD3 SAD4 SAD9 RAC1 RAC2 RAC6 RAC7 RAC9 RAD10 RAD3 RAD4 RAD5 RAD9
Photobacterium
Pseudomonas
Marinobacter
Idiomarina
Haliea
Domibacillus
Sphingobium
Fulvivirga
Niallia
Devosia
Galbibacter
Nocardioides
Hydrogenophaga
[Rhizobium] sphaerophysae group
Gaiella
Nitrospira
Lysinibacillus
Echinicola
Woeseia
Parahaliea
Novosphingobium
Ohtaekwangia
Desertimonas
Novibacillus
Planifilum
Other <0.5%
Thalassospira
Streptomyces
Modicisalibacter
Saccharospirillum
Halomonas
Cellvibrio
Fluviicola
Oceanobacillus
Bacillus
Marinimicrobium
Pir4 lineage
Gracilibacillus
Flavobacterium
Pedomicrobium
Rheinheimera
Microbulbifer
Methylophaga
Mycobacterium
Halobacillus
Mesobacillus
Ilumatobacter
Hyphomicrobium
Hahella
BD1-7 clade
Unclassified Genus


Figure S2

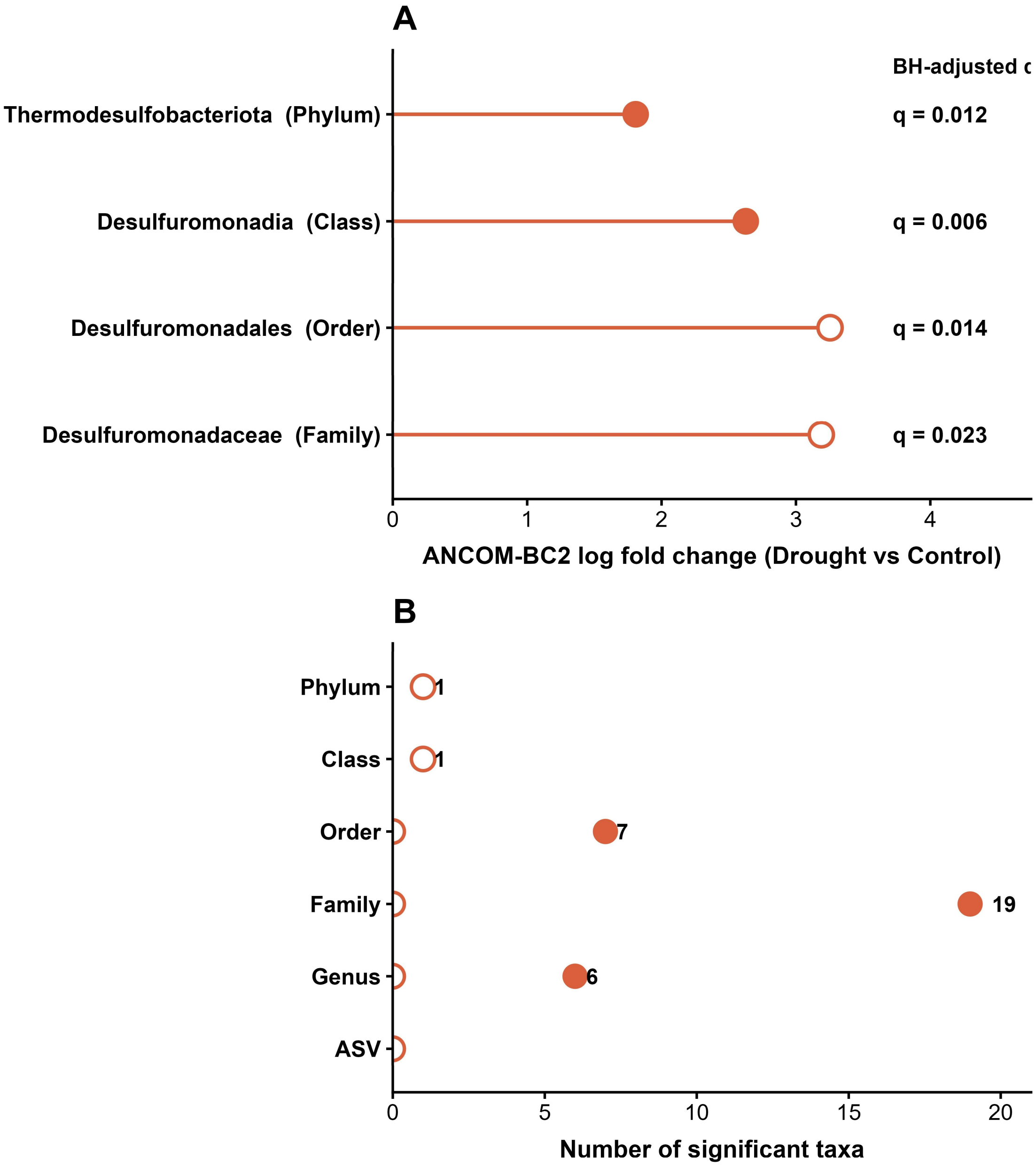

A
BH-adjusted
Thermodesulfobacteriota (Phylum)
q = 0.012
Desulfuromonadia (Class)
q = 0.006
Desulfuromonadales (Order)
q = 0.014
Desulfuromonadaceae (Family)
q = 0.023
0 1 2 3 4
ANCOM-BC2 log fold change (Drought vs Control)
B
Phylum 1
Class 1
Order 7
Family 19
Genus 6
ASV
0 5 10 15 20
Number of significant taxa


Figure S3

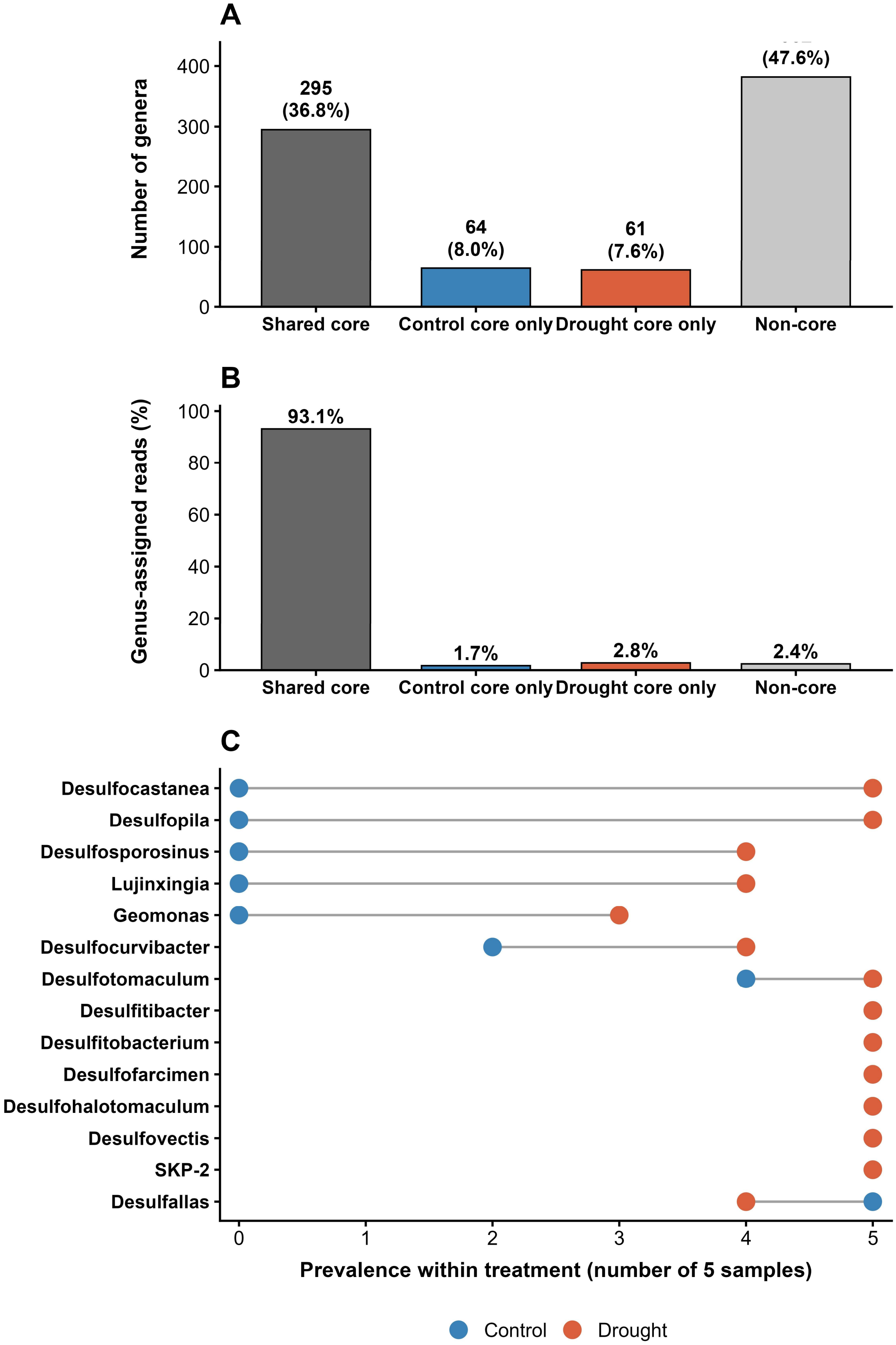

A
Number of genera
0
100
200
300
400
295
(36.8%)
64
(8.0%)
61
(7.6%)
(47.6%)
Shared core
Control core only
Drought core only
Non-core
B
Genus-assigned reads (%)
0
20
40
60
80
100
93.1%
1.7%
2.8%
2.4%
Shared core
Control core only
Drought core only
Non-core
C
Desulfocastanea
Desulfopila
Desulfosporosinus
Lujinxingia
Geomonas
Desulfocurvibacter
Desulfotomaculum
Desulfitibacter
Desulfitobacterium
Desulfofarcimen
Desulfohalotomaculum
Desulfovectis
SKP-2
Desulfallas
0
1
2
3
4
5
Prevalence within treatment (number of 5 samples)
Control
Drought


Figure S4
